# Spatial Multiplex Immunofluorescence Language Engine (SMILE) facilitates conversation-based proteomics imaging analysis

**DOI:** 10.64898/2026.12.12.773501

**Authors:** Emma C. Dyer, Manuel Schürch, Nidhi Kadam, William Lotter, Madeleine Torcasso, Alexander T. Pearson, Franziska Michor

## Abstract

Multiplex immunofluorescence (mIF) imaging captures the spatial organization of the tumor immune microenvironment at single-cell resolution, but its interpretation requires computational expertise. We present the Spatial Multiplex Immunofluorescence Language Engine (SMILE), a conversational vision-language model (VLM) for mIF trained on text derived entirely from measured spatial metrics. Using 589 non-small cell lung cancer images (546 patients), we converted 13 spatial metrics spanning cell-cell, neighborhood, and tissue scales into summaries and multi-turn conversations to fine-tune a medical-domain VLM. SMILE described spatial organization more accurately than its zero-shot base model (mean F1 score gain, 0.31 [95% CI 0.30–0.32]), including in an external cohort of 55 patients imaged on a different platform (0.26 [0.24–0.28]). A companion multiple-choice model, SMILE-MCQ, likewise exceeded its zero-shot base model in balanced accuracy (gain, 0.27 [0.24–0.29] internally; 0.16 [0.12–0.20] externally). SMILE establishes measured spatial metrics as a language for mIF images, enabling conversational interrogation of tissue architecture.

**Graphical Abstract:** 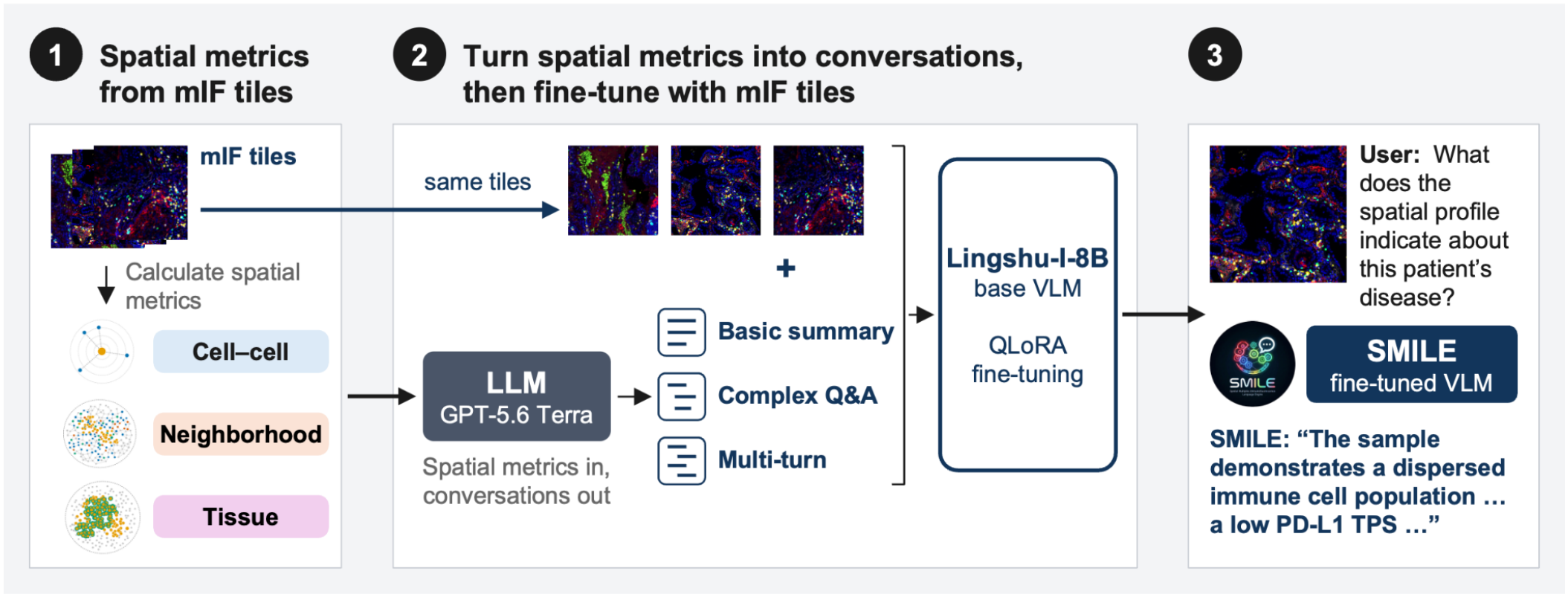

## Introduction

Multiplex immunofluorescence (mIF) imaging resolves the spatial organization of the tumor immune microenvironment at single-cell resolution, and this organization is associated with prognosis and response to immunotherapy.^1–4^ Extracting this biological information from mIF images requires cell segmentation, phenotyping, and spatial metric evaluation that rely on bioinformatics experience, thus limiting who can interrogate these data.^5,6^ Generative vision-language models (VLMs), which couple a vision encoder to a large language model (LLM), can answer free-text questions about an image, potentially replacing a multistep analytical pipeline with a conversational interface.^7,8^ However, existing biomedical generative VLMs are trained predominantly on brightfield histology, radiology, and natural images, rather than being developed or evaluated for quantitative spatial reasoning over mIF images.

Language entered foundation models (FMs) first as training data, through contrastive vision-language encoders that align image embeddings to paired text,^9–13^ and such encoders now extend to spatial proteomics, spatial transcriptomics, hematology, and cytology.^14–20^ Instruction-tuning a vision encoder coupled to an LLM then made language the model’s output, leading to generative VLMs for histology, such as PathChat^21^ and SlideChat,^22^ for computed tomography, such as Merlin^23^ and CT-CHAT,^24^ and to open-weight, medically pretrained backbones such as MedGemma^25^ and Lingshu.^26^ However, these generative models have not been developed for spatial proteomics imaging, and it remains unknown whether VLMs can perceive spatial patterns in high-dimensional, multi-channel mIF images.

The largest barrier to developing a spatial proteomics generative VLM is the lack of biologically meaningful textual descriptions of mIF images. Where human-written text is too coarse or absent, recent work has generated synthetic language instead:^27^ TITAN^28^ aligns whole-slide embeddings to model-generated captions, and CellWhisperer^29^ converts curated transcriptomic metadata into training conversations. In both cases, the language describes properties of the sample, such as its diagnosis or tissue of origin, rather than quantities measured within the data, whereas in spatial proteomics the clinically relevant signal often lies in how cells are organized within the tissue.

Here we present the Spatial Multiplex Immunofluorescence Language Engine (SMILE), a generative VLM for mIF images trained on language derived entirely from measured spatial metrics. SMILE was trained on the DFCI-NSCLC cohort, 589 mIF images from 546 patients with non-small cell lung cancer (NSCLC) profiled using five fluorescent markers,^30,31^ and evaluated on an external cohort of 55 patients imaged with the same marker panel, the Monkman-NSCLC cohort (**Fig. 1a; Extended Data Fig. 1a**).^32^ From pre-processed cell tables, we computed 13 established spatial metrics spanning cell-cell, neighborhood, and tissue scales (**Fig. 1b-c**) and converted them into natural language summaries, question-answer pairs, and multi-turn conversations, which were used to train SMILE (**Fig. 1d**). We evaluated SMILE by extracting each spatial metric claim within a generated response and comparing it with the measured ground truth value for the image,^33^ and we developed SMILE-MCQ, a multiple-choice benchmark over the same metrics that isolates spatial metric prediction from text generation. SMILE is the first VLM to allow conversation-based interrogation of mIF images (**Fig. 1e**).

**Figure 1.**
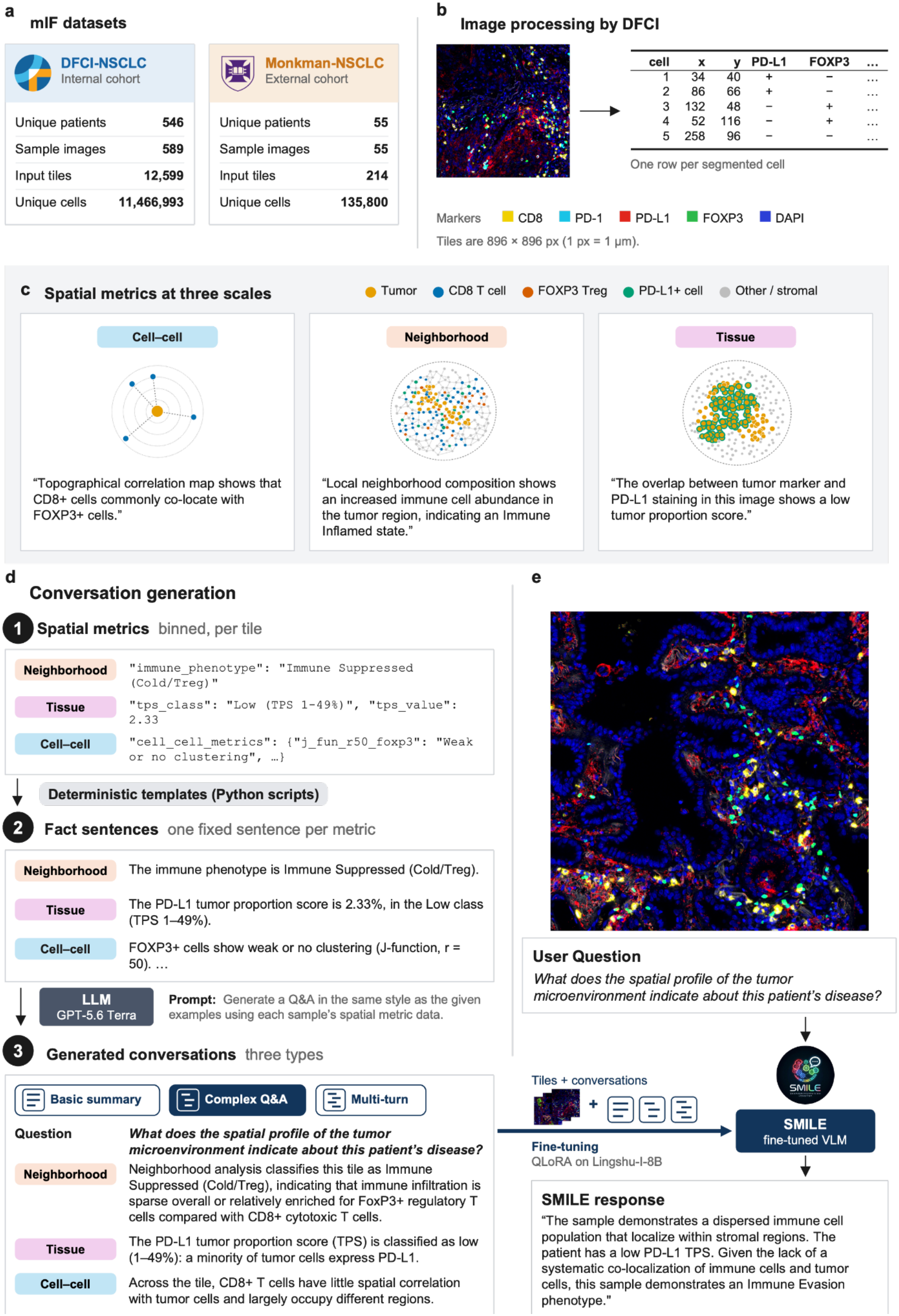
SMILE turns measured spatial metrics into language for multiplex immunofluorescence images. **a)** Cohorts. DFCI-NSCLC (model development): 589 multiplex immunofluorescence (mIF) images of non-small cell lung cancer (NSCLC) from 546 patients, divided into 12,599 tiles of 896 × 896 pixels containing 11,466,993 unique cells. Monkman-NSCLC (external validation): one tissue-microarray core from each of 55 patients, 214 tiles and 135,800 unique cells. Both cohorts were stained for CD8, PD-1, PD-L1 and FoxP3 with a nuclear counterstain (DAPI). **b)** Image processing converts each image into a table with one row per segmented cell, holding the centroid coordinates and marker positivity of the cell. Tiles are rendered with a fixed color key (CD8, yellow; PD-1, cyan; PD-L1, red; FoxP3, green; DAPI, blue). **c)** Spatial metrics are computed from the cell table at three scales and each is expressed as a categorical finding: cell–cell (left panel; pairwise arrangement of cell populations: J-function, Ripley’s K, topographical correlation map, nearest-neighbor distance and Spatiopath accumulation distance), neighborhood (middle pannel; immune phenotype from the local composition around each cell) and tissue (right panel; PD-L1 tumor proportion score, TPS). Thirteen findings are recorded per tile. **d)** Generation of the training text descriptions. (1) The class of each finding is stored for every tile. (2) Fixed templates convert each class into one fact sentence. (3) A general-purpose language model (GPT-5.6 Terra) receives a tile’s fact sentences, without the image, and writes one of three types of text: a basic summary, a complex question and answer, or a multi-turn conversation. Each text is accepted only if an independent extraction of its claims matches the tile’s findings (Methods). **e)** SMILE is a medical vision-language model (Lingshu-I-8B) fine-tuned with QLoRA on the resulting image–text pairs. At inference it receives only the tile and a question.

## Results

### A vision-language model for spatial multiplex immunofluorescence imaging

We developed SMILE in three phases: spatial metric curation and calculation, training conversation generation, and conversational model training. We selected established spatial metrics and clinically used scores that capture three scales of cellular organization (Methods). For cell-cell interactions, we derived metrics from Ripley’s K,^34^ J-function,^35,36^ topographical correlation mapping (TCM),^37^ Spatiopath,^38^ and nearest neighbor distance (NND; **Extended Data Fig. 2**). For neighborhood interactions, each sample was assigned one of the cellular neighborhoods previously established in spatial profiling studies of NSCLC, which we term Immune Phenotypes (Methods).^39–45^ For the tissue level, we chose the PD-L1 tumor proportion score (TPS), a biomarker that is currently used to inform treatment decisions in NSCLC.^46,47^ All metrics were calculated from the cell positions and cell type annotations produced by image pre-processing (Methods).

To give SMILE a language for these metrics, each sample’s spatial metrics were summarized into thirteen deterministic fact sentences, which serve as the reference both for generating training conversations and for checking the facts stated in generated text. A general-purpose frontier LLM, GPT-5.6-Terra,^48^ generated three conversation types from these sentences: a basic summary, a complex question and answer (Q&A), and a multi-turn conversation. We then fine-tuned an open-weight, medical-domain VLM, Lingshu-I-8B, on the paired images and conversations with QLoRA^49^ to yield SMILE (**Fig. 2a-b**; see Methods for training data generation and SMILE training). Lingshu-I-8B was chosen as the base model because it performed best in a multiple-choice comparison of open-weight VLMs (below; **Table 1**).

**Figure 2.**
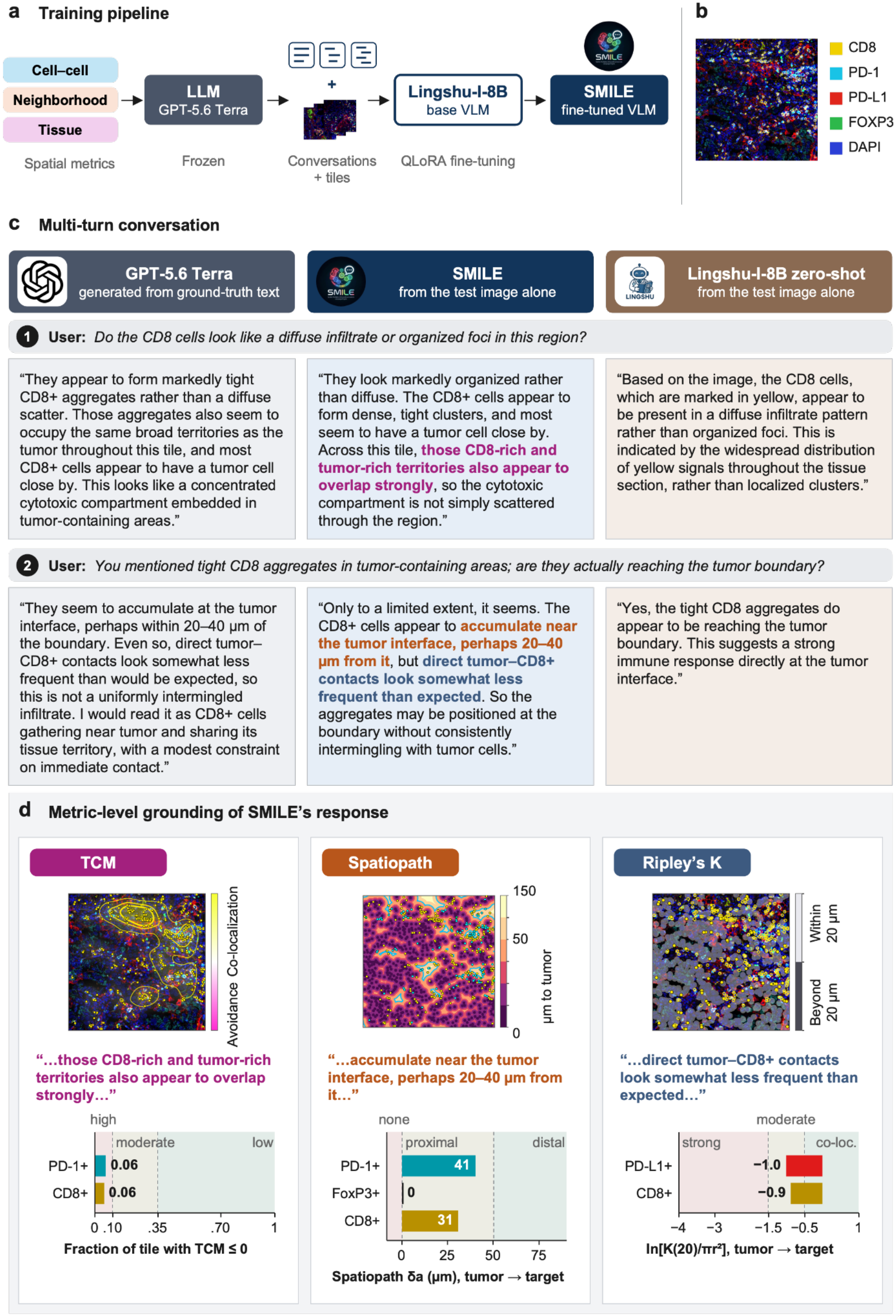
SMILE describes spatial organization using measured spatial metrics as its conversational basis. **a)** Training scheme. Spatial metrics computed for each tile at three scales (cell–cell, neighborhood and tissue) are converted to text by a language model (GPT-5.6 Terra), and the text is paired with the tile images to fine-tune the base vision-language model (Lingshu-I-8B) with QLoRA, giving SMILE. **b)** A tile from a held-out DFCI-NSCLC test patient with the marker color key. **c)** The first two turns of a conversation about the tile in **b**. For each question, three responses are shown: the reference written by GPT-5.6 Terra from the tile’s measured findings without the image (gray); SMILE, from the image (blue); and the base model Lingshu-I-8B without fine-tuning, given the same image, instructions and conversation history (brown). Model responses were generated with greedy decoding. Colored phrases in SMILE’s responses are the statements examined in **d** (same colors as the panel titles in **d**). The tile was chosen among the test conversations in which SMILE’s first two replies state every finding of the reference and nothing that contradicts the measurements (11 of 1,179 conversations; Methods). **d)** Spatial statistics underlying three statements made by SMILE in **c**; each column shows the statistic on the tile (top), the quoted statement (middle) and the measured values with their class boundaries (bottom). Left, topographical correlation map (TCM) between CD8+ cells and tumor cells; contours enclose regions of co-localization, and the bar chart gives the fraction of the tile in which the two populations are not co-localized (TCM ≤ 0; lower values indicate stronger co-localization; class boundaries at 0.10 and 0.35; CD8+, 0.06; PD-1+, 0.06; both strong co-localization). Center, Spatiopath: distance from each position to the nearest tumor cell, with immune cells overlaid; δa is the distance at which a population accumulates around tumor cells (CD8+, 31; PD-1+, 41; both proximal, ≤50; FoxP3+, 0, no significant accumulation). Right, Ripley’s K: region within 20 of a tumor cell, with CD8+ cells inside or outside it; bars show ln[K(20)/πr²] between tumor cells and CD8+ (−0.9) or PD-L1+ cells (−1.0; both moderate avoidance; class boundaries at −1.5 and −0.5). Distances in µm (1 pixel = 1 µm).

**Table 1.** Balanced accuracy of fine-tuned and zero-shot vision-language models on spatial-metric multiple-choice questions.

|  | **Fine-tuned Balanced Accuracy** |  |  | **Zero-shot Balanced Accuracy** |  |  |
| **Model** | SMILE-MCQ | Fine-tuned MedGemma 1.5 | Fine-tuned Gemma 4<sup>a</sup> | Lingshu-I-8B | MedGemma 1.5<sup>b</sup> | Gemma 4 |
|---|---|---|---|---|---|---|
| **Cell-Cell** |  |  |  |  |  |  |
| J-Function | 0.509 [0.478, 0.537] | 0.437 [0.402, 0.470] | 0.333 [0.333, 0.333] | 0.381 | 0.264 | 0.365 |
| Ripley’s K | 0.564 [0.515, 0.609] | 0.562 [0.516, 0.603] | 0.333 [0.333, 0.333] | 0.322 | 0.265 | 0.328 |
| Topographical Correlation Map | 0.633 [0.591, 0.671] | 0.632 [0.581, 0.674] | 0.333 [0.333, 0.333] | 0.278 | 0.003 | 0.306 |
| Nearest Neighbor Distance | 0.558 [0.525, 0.588] | 0.533 [0.492, 0.570] | 0.333 [0.333, 0.333] | 0.387 | 0.257 | 0.369 |
| Spatiopath | 0.464 [0.433, 0.494] | 0.415 [0.388, 0.442] | 0.333 [0.333, 0.333] | 0.334 | 0.086 | 0.327 |
| **Neighborhood** |  |  |  |  |  |  |
| Immune Phenotype | 0.799 [0.733, 0.850] | 0.781 [0.715, 0.830] | 0.333 [0.333, 0.333] | 0.336 | 0.341 | 0.419 |
| **Tissue** |  |  |  |  |  |  |
| TPS (PD-L1) | 0.735 [0.658, 0.793] | 0.724 [0.626, 0.785] | 0.742 [0.666, 0.789] | 0.348 | 0.336 | 0.438 |

Balanced accuracy (mean of the three per-class recalls; 0.33 for any constant answer) on the held-out DFCI-NSCLC test patients for three open-weight vision-language models: Lingshu-I-8B (medical; fine-tuned model = SMILE-MCQ), MedGemma 1.5 4B (medical) and Gemma 4 E4B (general purpose). Fine-tuned: one adapter per base model trained on all seven question families with an identical recipe (Methods). Zero-shot: the base model with the same instructions and no adapter. Every question was presented under the three cyclic orders of its answer options; the majority answer was scored, and responses that did not match exactly one answer option counted as incorrect. Values in brackets are 95% confidence intervals from 2,000 bootstrap resamples of patients. Number of questions (patients): J-function, 1,500 (49); Ripley's K, 1,216 (49); topographical correlation map, 1,500 (49); nearest-neighbor distance, 1,500 (49); Spatiopath, 1,500 (49); immune phenotype, 505 (55); TPS, 1,027 (55).
<sup>a</sup> Fine-tuned Gemma 4 gave the same answer to every question of the family (balanced accuracy exactly 0.333; the confidence interval is degenerate).
<sup>b</sup> Zero-shot MedGemma 1.5 frequently answered with an option letter or number rather than the option text, which was scored as incorrect; values below 0.33 reflect unanswered questions, not systematically wrong answers

### SMILE converses about spatial cellular organization within mIF images

We first compared SMILE’s responses on unseen images with the GPT-5.6-Terra generated conversations and with zero-shot Lingshu-I-8B responses on the same image. SMILE’s responses most often referenced the same key distinguishing spatial features as the unseen reference text, whereas zero-shot Lingshu-I-8B tended to reference the general presence or absence of certain colors within the image. In a multi-turn conversation (**Fig. 2c**), SMILE and GPT-5.6-Terra both described marked tight clustering of CD8+ cells occurring throughout the tile as “cytotoxic compartment[s],” whereas zero-shot Lingshu-I-8B stated the opposite, that CD8+ cells “appear to be present in a diffuse infiltrate pattern rather than organized foci.” We confirmed SMILE’s statements against visualizations and quantifications of the spatial metrics it referenced (**Fig. 2d; Extended Data Fig. 2**; example selection in Methods). Zero-shot Lingshu-I-8B often made no statement about the spatial metrics at all: on the DFCI-NSCLC test set, it stated no finding about any of the 13 spatial metrics in 87% of basic summaries, 24% of Q&A answers and 15% of multi-turn answer turns, compared with 0%, 0.2% and 0.7% for SMILE. (**Supplementary Table 16c**).

We next quantified SMILE’s accuracy with a verifier, a GPT-5.6-Terra call that reads only the generated text, never the ground truth, and for each spatial metric extracts the class the text states or records that the metric was not mentioned or could not be assessed (**Fig. 3a**; Methods). The verifier-extracted classes were then compared with the image’s ground truth spatial metrics (**Extended Data Fig. 3b-d**).

**Figure 3.**
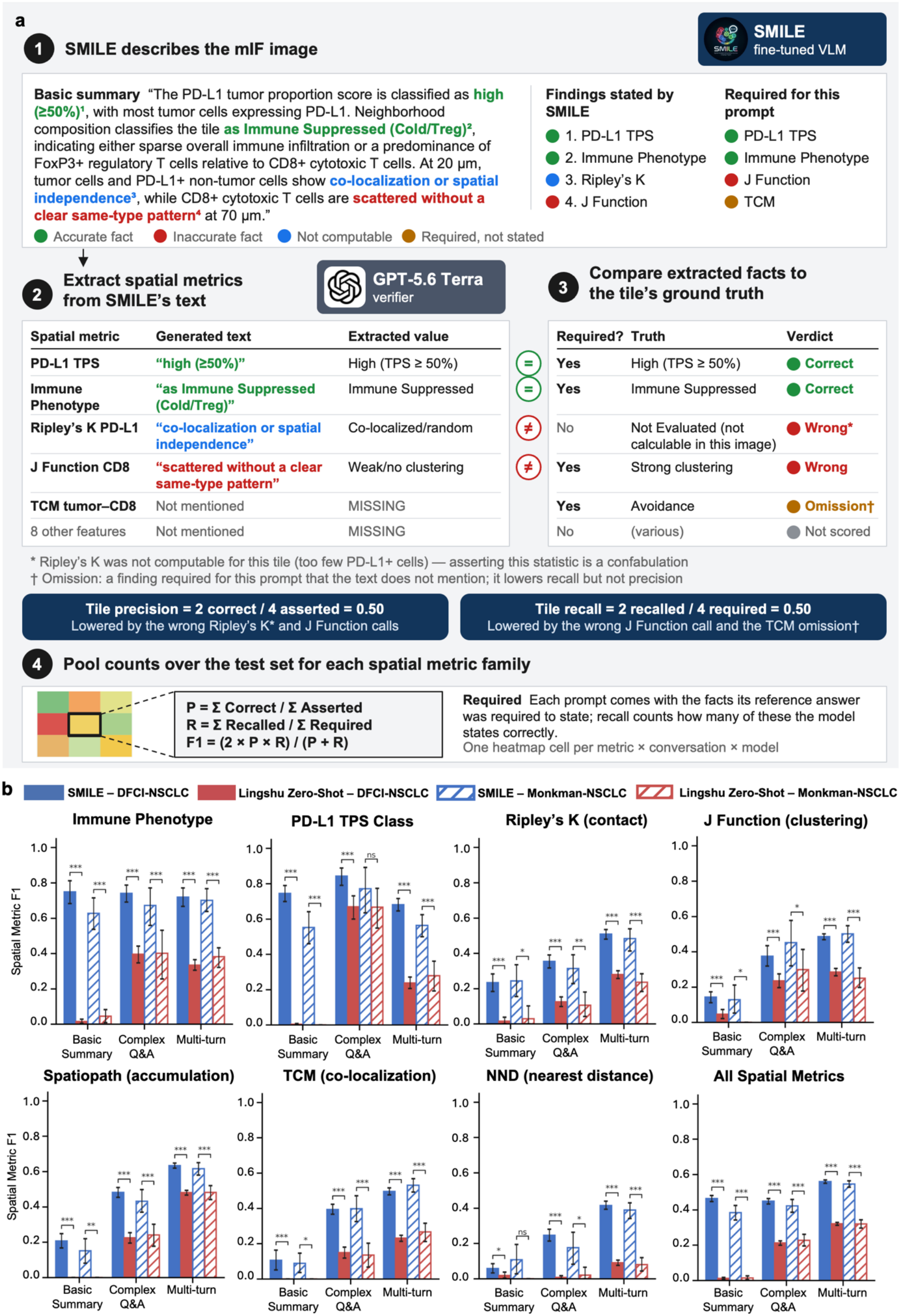
Fact-level evaluation shows that SMILE states measured spatial metrics more accurately than its base model, in internal and external cohorts. **a)** Fact-level scoring of generated text, illustrated with a basic summary of one test tile. (1) SMILE describes the tile from the image and a generic question. Each prompt carries required findings: those its reference text was required to state (for basic summaries, the immune phenotype, the PD-L1 TPS class and the two cell–cell findings with the rarest classes on the tile; here, J-function CD8 and TCM tumor–CD8). Neither SMILE nor the verifier is told which findings are required. (2) A verifier (GPT-5.6 Terra), given only the generated text, returns for each of the 13 findings the class the text states, "not evaluated" or "missing" (not mentioned). (3) Each stated class is compared with the tile’s measured class. A class that does not match, or any class stated for a finding that could not be computed for the tile (*), is incorrect: it lowers precision and, if the finding is required, recall. A required finding that is not mentioned is an omission (†): it lowers recall but not precision. Findings neither stated nor required are not scored. For this tile, precision is 2 correct of 4 stated (0.50) and recall is 2 of 4 required findings stated correctly (0.50). (4) Counts are pooled over the test set for each metric family, conversation type and model to give precision (correct statements / statements), recall (required findings stated correctly / required findings) and their harmonic mean, F1. **b)** F1 of SMILE (blue) and of the base model without fine-tuning (Lingshu-I-8B zero-shot; red) for each metric family and all findings pooled, in three conversation types (basic summary; complex question and answer; multi-turn conversation, scored per turn). Solid bars, held-out DFCI-NSCLC test patients (n = 55 patients; 1,254 summaries, 1,230 question–answer pairs and 4,656 conversation turns); hatched bars, external Monkman-NSCLC cohort without retraining (n = 55 patients; 212, 194 and 785). Error bars, 95% confidence intervals from 2,000 bootstrap resamples of patients. Brackets compare SMILE with zero-shot within a cohort (two-sided paired permutation test across patients, 10,000 permutations, Benjamini–Hochberg adjusted across the 24 comparisons of that cohort): *P < 0.05, **P < 0.01, ***P < 0.001; ns, not significant. Comparisons between cohorts are in **Supp. Fig. 6** and **Supp. Table 7**; precision and recall separately in **Supp. Fig. 4**. TCM, topographical correlation map; NND, nearest-neighbor distance; TPS, tumor proportion score.

SMILE significantly outperformed Lingshu-I-8B zero-shot in correctly identifying quantifiable spatial metrics across all levels of tissue architecture and all conversation types on the held-out DFCI-NSCLC cohort and for 22 of 24 family-type combinations on the external Monkman-NSCLC cohort (**Fig. 3b; precision and recall in Extended Data Fig. 4; secondary analyses in Extended Data Fig. 5**). Because generated text is scored as a set of asserted facts, we report precision, recall, and F1 SCORE (Methods). Across all spatial metrics and conversation types, SMILE’s average F1 score was 0.31 higher (95% CI, 0.30-0.32) than that of zero-shot Lingshu-I-8B (p<0.001), with the widest margin in basic summaries (0.45 higher; p<0.001). On Monkman-NSCLC, evaluated without retraining, the average F1score improvement over Lingshu-I-8B was +0.26 (95% CI, 0.24-0.28), and SMILE’s F1 score did not differ significantly from DFCI-NSCLC for any cell-cell or neighborhood-level spatial metric; only PD-L1 TPS decreased (p=0.001, **Extended Data Fig. 6; Supplementary Table 7**).

When comparing SMILE’s performance across levels of tissue architecture, the neighborhood-level immune phenotype and the tissue-level PD-L1 TPS were the most accurately described spatial metrics, with mean F1 scores across conversation types of 0.74 (95% CI 0.69–0.78) and 0.76 (95% CI 0.73–0.79). Cell–cell metrics differed most between conversation types: pooled over the five cell–cell metrics, SMILE’s F1 score was 0.17 (95% CI 0.15–0.19) in basic summaries and 0.53 (95% CI 0.52–0.54) in multi-turn conversations (difference 0.36

[95% CI 0.34–0.39]; P < 0.001). The same pattern held in the Monkman-NSCLC cohort (0.16 [95% CI 0.12–0.20] versus 0.53 [95% CI 0.51–0.55]; P < 0.001; **Supplementary Table 7**). In basic summaries the lower F1 scores reflected mainly cell–cell findings that SMILE did not mention rather than incorrect statements, suggesting that SMILE reports cell–cell features accurately when asked about them directly but seldomly volunteers them in a summary.

### SMILE-MCQ predicts spatial metrics in closed-form multiple choice questions

To measure how well a VLM discriminates differences in each spatial metric across images, we trained a second model, SMILE-MCQ, on multiple-choice questions (MCQs) in which each spatial metric value is assigned one of three categorical designations (Supplementary Table 2; cutoffs in Methods). Because each question has exactly one correct answer, we evaluated SMILE-MCQ with balanced accuracy, which is 0.33 under random classification and prevents a model from scoring well by favoring the most common answer (Methods). SMILE-MCQ was trained by QLoRA supervised fine-tuning of Lingshu-I-8B on questions that encompass all three levels of tissue architecture (Fig. 4a). On the 55-patient held-out test set from the internal DFCI-NSCLC cohort, SMILE-MCQ balanced accuracy exceeded chance for every spatial metric (p < 0.002 after Holm correction, Fig. 4b; Extended Data Fig. 7a), with a mean of 0.55 across cell-cell level features, 0.80 on the neighborhood-level Immune Phenotype, and 0.74 on tissue-level PD-L1 TPS.

**Figure 4.**
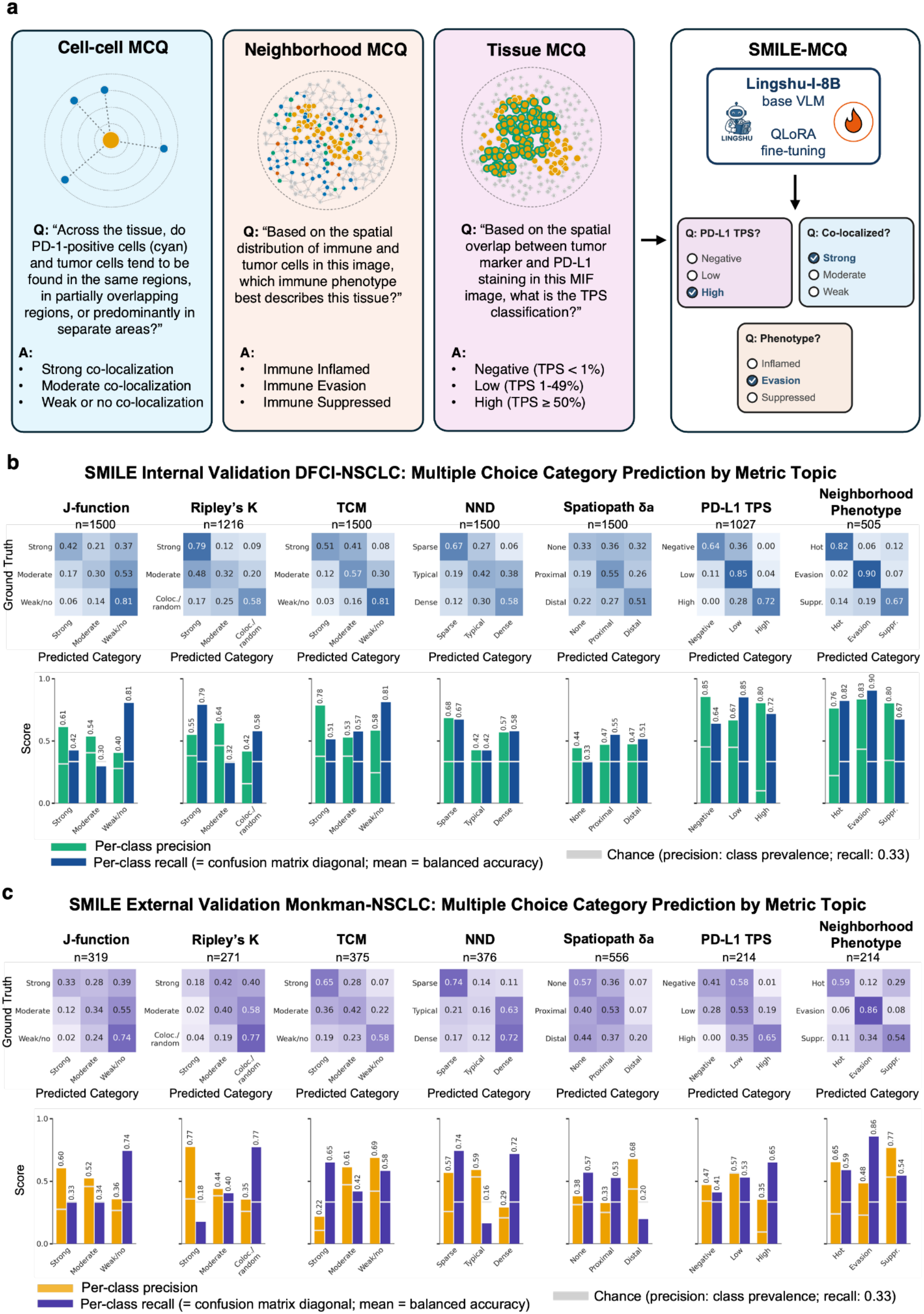
SMILE-MCQ predicts the class of every spatial metric from the image in internal and external cohorts. **a)** Multiple-choice evaluation. Each spatial metric is posed as a three-option question about the tile, grouped by scale: cell–cell (five question families; the example asks about co-localization of PD-1+ cells with tumor cells), neighborhood (immune phenotype) and tissue (PD-L1 TPS). One adapter, SMILE-MCQ, is fine-tuned (QLoRA on Lingshu-I-8B) on all seven question families and answers each question from the image. **b)** Class-level performance of SMILE-MCQ on held-out DFCI-NSCLC test patients. Top, confusion matrices (rows, measured class; columns, predicted class; each row sums to 1, so the diagonal is the per-class recall). Bottom, per-class precision (green) and recall (blue); the pale line on each bar marks chance (class prevalence for precision; 0.33 for recall). Each question was presented under the three cyclic orders of its answer options and the majority answer was scored. Number of questions: J-function, 1,500; Ripley’s K, 1,216; TCM, 1,500; NND, 1,500; Spatiopath δa, 1,500 (49 patients each); PD-L1 TPS, 1,027; neighborhood phenotype, 505 (55 patients each). Balanced accuracy (mean per-class recall) was 0.51, 0.56, 0.63, 0.56, 0.46, 0.74 and 0.80, respectively, each above chance (P < 0.002, patient-level bootstrap test, Holm adjusted). **c)** The same model applied without retraining to the external Monkman-NSCLC cohort (55 patients, 214 tiles); precision in yellow and recall in violet. Number of questions: 319, 271, 375, 376, 556, 214 and 214; balanced accuracy 0.47, 0.45, 0.55, 0.54, 0.43, 0.53 and 0.66, each above chance (P < 0.002, Holm adjusted). Classes: J-function, strong, moderate, or weak or no clustering of cells of one type; Ripley’s K, strong avoidance, moderate avoidance, or co-localized or random arrangement of tumor and immune cells at short range; TCM (topographical correlation map), strong, moderate, or weak or no co-localization with tumor; NND (nearest-neighbor distance), sparse, typical or dense, by proximity of immune cells to the nearest tumor cell; Spatiopath δa, no, proximal or distal accumulation of immune cells around tumor; PD-L1 TPS (tumor proportion score), negative (<1%), low (1–49%) or high (≥50%); neighborhood phenotype, immune inflamed (hot), immune evasion or immune suppressed.

To determine which open-weight VLM FM best aligns textual descriptions of spatial metrics with mIF images, we applied the same multiple-choice fine-tuning to Gemma 4, a domain agnostic VLM FM, and MedGemma 1.5, a medical-domain pretrained VLM FM (see Methods for the rationale and training details). After fine-tuning, Gemma 4 performed at random (balanced accuracy 0.33, consistent with selecting the same answer for every question) for all but the tissue-level PD-L1 TPS score (balanced accuracy 0.74, CI 0.67-0.79). Among the medical-domain pre-trained VLMs, Lingshu-I-8B outperformed MedGemma 1.5 at the cell-cell level (mean balanced accuracy over the five cell-cell metrics, 0.55 [95% CI, 0.53-0.56] versus 0.52 [0.50-0.53]) and performed similarly on Immune Phenotype (0.80 [0.73-0.85] versus 0.78 [0.72-0.83]) and PD-L1 TPS (0.74 [0.66-0.79] versus 0.72 [0.63-0.79]) (**Table 1; each of the 13 labels in Extended Data Fig. 7c**). Without fine-tuning, none of the three models exceeded random chance on any cell-cell question family (balanced accuracy 0.00-0.39; **Extended Data Fig. 8**).

When evaluated on an external cohort (Monkman-NSCLC), SMILE-MCQ maintained performance with a balanced accuracy above chance across all spatial metric families (**Fig. 4c, Extended Data Fig. 7b**). Performance among individual classes decreased compared to the internal cohort, which was likely driven by exceedingly small sample sizes in some classes (**Extended Data Fig. 1b; Supplementary Table 3**). Balanced accuracy was lower on Monkman-NSCLC for every family (differences 0.02–0.20) and significantly so for PD-L1 TPS (0.74 versus 0.53) and Ripley’s K (0.56 versus 0.45; Holm-adjusted P = 0.013 and 0.020; **Fig. 5a** and **Supplementary Table 9**). The drop for PD-L1 TPS coincided with fewer tumor cells per tile in Monkman-NSCLC (median 163 versus 417); the difference between cohorts in the main error, tiles classified as “Low” when the measured class was “Negative”, was no longer apparent after accounting for the number of tumor cells per tile (**Extended Data Fig. 9**). Ripley’s K, which is calculated between PD-L1+ and tumor cells, was most likely also impacted by small numbers of PD-L1+ cells within the Monkman-NSCLC cohort samples.

**Figure 5.**
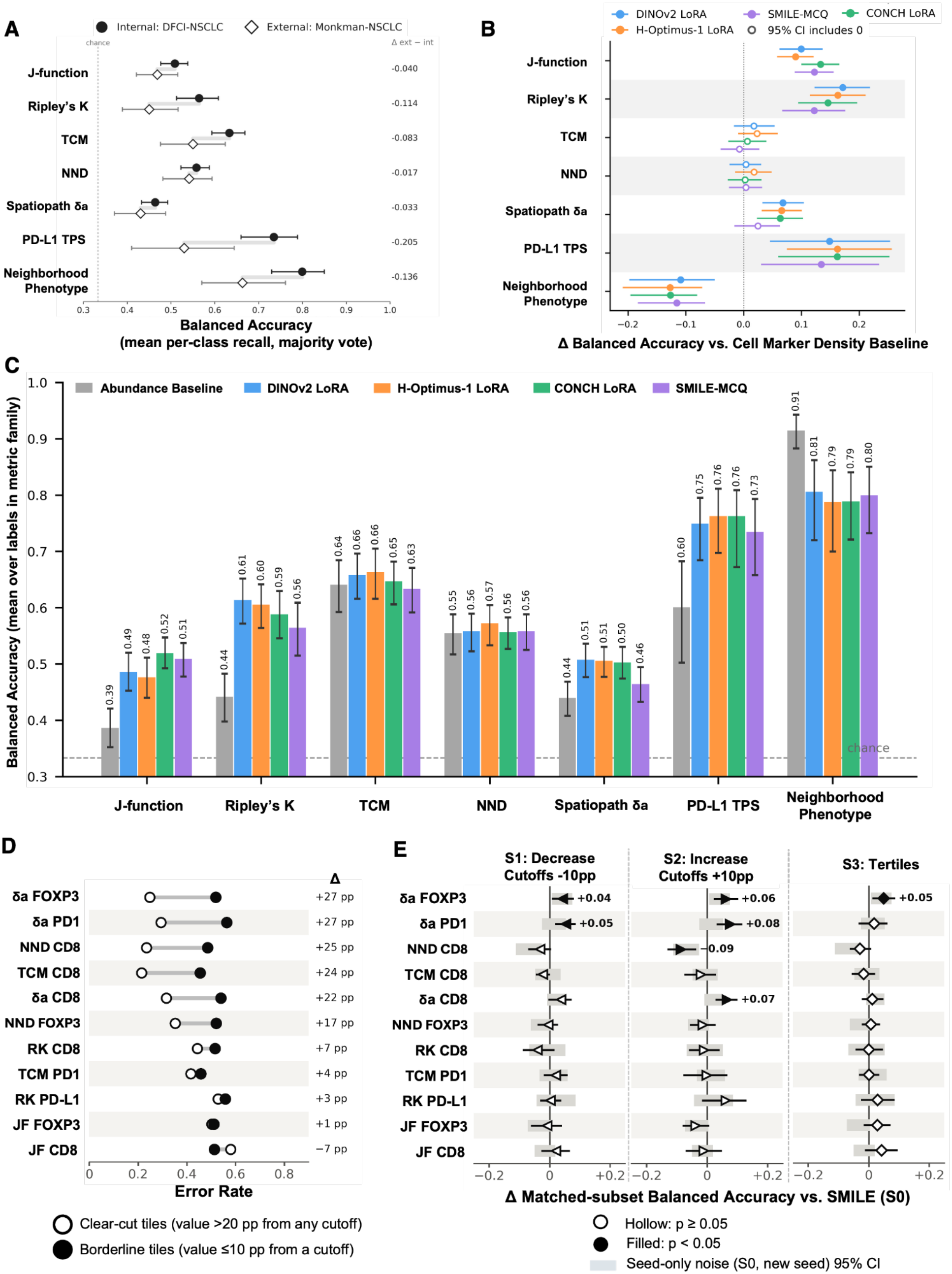
External generalization, comparison with vision-only models, and sensitivity to class boundaries for SMILE-MCQ. **a)** Balanced accuracy of SMILE-MCQ per metric family on held-out DFCI-NSCLC test patients (filled circles) and on the external Monkman-NSCLC cohort (open diamonds); bars, 95% confidence intervals from 2,000 bootstrap resamples of patients; the difference (external − internal) is printed at right; dotted line, chance (0.33). Balanced accuracy was significantly lower in the external cohort for PD-L1 TPS and Ripley’s K (two-sided permutation test of the cohort label across patients, 10,000 permutations; Holm-adjusted P = 0.013 and 0.020; other families, P ≥ 0.06; Supplementary Table 9). **b)** Difference in balanced accuracy from an abundance baseline for three vision-only models and for SMILE-MCQ. The vision-only models are pretrained image encoders adapted with LoRA and given a classification head: DINOv2 (trained on natural images), H-Optimus-1 (trained on hematoxylin and eosin histology) and the image encoder of CONCH (a vision-language model trained on histopathology image–caption pairs). The Abundance Baseline is a classifier given only the numbers and fractions of each cell type in the tile, with no spatial information; values above zero therefore indicate information beyond cell composition. All models were trained on the same training patients and scored on the same test questions (n = 8,748 questions, 55 patients). Points, difference in balanced accuracy; lines, 95% confidence intervals from a paired bootstrap of patients (2,000 resamples); open symbols, interval includes zero. **c)** Balanced accuracy of the five systems in **b** per metric family, computed over all questions of the family as in Table 1; error bars, 95% confidence intervals (2,000 patient bootstrap resamples); dashed line, chance. Mean balanced accuracy over the seven families was 0.57 for the abundance baseline, 0.62–0.63 for the three vision-only models and 0.61 for SMILE-MCQ. SMILE-MCQ exceeded the Abundance Baseline for the J-function (+0.12), Ripley’s K (+0.12) and PD-L1 TPS (+0.13), did not differ from it for TCM, NND and Spatiopath δa, and, like all three vision-only models, was below it for Immune Phenotype (−0.12). SMILE-MCQ was lower than all three vision-only models for Spatiopath δa (−0.04; P = 0.009, 0.008 and 0.005) and lower than DINOv2 for Ripley’s K (−0.05; P = 0.019); no other difference between SMILE-MCQ and a vision-only model had a confidence interval excluding zero (Supplementary Table 12). P values are two-sided, from the paired bootstrap, and not adjusted for multiple comparisons. **d)** Error rate of multiple-choice predictions for the 11 cell–cell features on tiles whose measured value lies far from every class boundary (clear-cut; more than 20 percentage points of the cohort distribution from any boundary; open circles) and near a boundary (borderline; within 10 points; filled circles), with the difference (borderline − clear-cut) at right. Features are ordered by this difference. Tiles with no significant accumulation (δa = 0) are excluded because that class is defined by a significance test rather than a boundary. **e)** Effect of moving the class boundaries. Models were retrained with every boundary lowered (S1) or raised (S2) by 10 percentage points of cohort prevalence, or replaced by tertiles (S3), and compared with the model trained on the original boundaries (S0) on the test questions whose class is unchanged by the move (461–1,122 questions per comparison). Symbols (left-pointing triangles, S1; right-pointing triangles, S2; diamonds, S3), difference in balanced accuracy from S0; lines, 95% confidence intervals from a paired bootstrap of patients (2,000 resamples); filled symbols, P < 0.05; values are printed for significant differences; P values are not adjusted for multiple comparisons. Gray band, 95% confidence interval of the difference between two models trained on the original boundaries with different random seeds (604–1,188 questions). Panels **d** and **e** use SMILE-MCQ adapters for this analysis (Methods). RK, Ripley’s K; JF, J-function; δa, Spatiopath accumulation distance; TCM, topographical correlation map; NND, nearest-neighbor distance; pp, prevalence points.

To determine whether coupling a vision encoder to a language decoder sacrifices image-derived spatial information, we compared SMILE-MCQ with three vision-only foundation models trained directly on the same labels with the same patient-level split: a domain-agnostic, self-supervised natural-image model (DINOv2),^50^ a hematoxylin-and-eosin (H&E) pathology model (H-Optimus-1),^51^ and the image encoder of an H&E VLM (CONCH)^13^ (see Methods for adaptation and training details). We also trained an Abundance Baseline, a multi-task linear classifier given only each tile’s per-marker cell counts and proportions, which estimates how much of each label is recoverable from tissue composition alone. SMILE-MCQ achieved a mean balanced accuracy of 0.61 across metric families, compared with 0.62-0.63 for the three vision-only models and 0.57 for the Abundance Baseline (**Fig. 5b-c, Supplementary Table 12**). Its balanced accuracy was comparable to that of any encoder for the J-function, TCM, NND, PD-L1 TPS and Immune Phenotype (95% CI of the paired differences include zero), and lower for Spatiopath (by 0.04 against all three) and for Ripley’s K (by 0.05 against DINOv2). SMILE-MCQ exceeded the Abundance Baseline for the J-function, Ripley’s K and PD-L1 TPS (by 0.12-0.13), showing that it uses the arrangement of cells and not only their abundance for these labels, whereas TCM and NND were largely predictable from cell composition at tile scale. All four image models were below the Abundance Baseline for Immune Phenotype, which is expected because Immune Phenotype is assigned by clustering local cell composition. Together, these results indicate that adding a language decoder results in minimal loss of the spatial information recoverable from the image (less than 0.02 in mean balanced accuracy), while it adds a natural-language interface.

We next sought to understand where SMILE-MCQ most commonly made mistakes. Because many of the spatial metrics exist as continuous scores before being assigned a multiple-choice category, we first investigated whether tiles whose scores fell close to a decision boundary were incorrectly categorized more often (**Fig. 5d**; Methods). Tiles with scores far away from decision boundaries (+20 prevalence points from any cutoff) had a lower error rate than borderline tiles (≤ 10 prevalence points from a cutoff) in all but one cell-cell level continuous spatial metric, the J Function between tumor cells and CD8+ cells, which is one of the lowest-prevalence spatial metrics. We also retrained SMILE-MCQ with three alternative sets of decision boundaries for the continuous cell-cell level metrics (**Fig 5e; Extended Data Fig. 10b–d**; boundary definitions in Methods). On a matched subset of test samples, SMILE-MCQ’s performance was largely robust to boundary selection; the few significant changes were modest (|Δ| ≤ 0.09) and, in all but one case, favored the alternative boundaries. SMILE-MCQ thus performs best on samples that have less ambiguity in the spatial metric’s pattern, and the boundary choice has little influence on model performance, indicating that SMILE-MCQ is most likely learning recognizable spatial patterns and not relying on image artifacts to make its predictions. Altogether, SMILE recovers multi-level cellular organization from mIF images alone, generalizes to an independent cohort and imaging platform, performs comparably to vision-only foundation models while capturing information beyond cell composition, and describes these findings through natural-language conversation.

## Discussion

Current mIF analysis tools rely on complex bioinformatics pipelines, making it difficult for domain experts in cellular morphology, like clinical pathologists, to explore and analyze these images. SMILE overcomes the central challenge in creating a generative VLM for mIF imaging—lack of paired textual data—by converting spatial metrics grounded in the spatial profiling literature into text-based conversation. VLMs in other biomedical domains are often descriptive tools, offering features like tissue type classification, mutation status identification, or cell type classification, whereas SMILE describes spatial patterns that have analytical significance. By using spatial metrics as the foundation for SMILE’s vocabulary, we also could empirically fact-check SMILE’s responses and determine each response’s accuracy.

Although open-weight VLM FMs have become larger and more capable, SMILE clearly outperformed zero-shot open-weight VLMs. Without fine-tuning, none of the three evaluated open models exceeded random chance on any cell-cell question family (**Table 1; Extended Data Fig. 8**), whereas SMILE-MCQ performed above chance on all spatial metrics and, in the conversational setting, SMILE improved F1 score over zero-shot Lingshu-I-8B. In our evaluation, current open-weight VLMs therefore did not capture mIF spatial biology without vision-text alignment through fine-tuning, making SMILE a step towards highly performant conversational mIF VLMs.

SMILE has several limitations. First, in both generating a textual training corpus and when fine-tuning SMILE, system-prompt engineering plays a large and often unpredictable role: iterating system prompts can greatly affect the language the model uses, the confidence level that it asserts, and overprediction of in-between value answer choices, making system prompts a new “black box” in model tuning beyond traditional hyperparameter selection. Second, SMILE accepts input images in RGB format, with each color channel corresponding to a specific marker, and is at present not generalizable to other panels; its training framework is applicable to marker panels between 5-7 markers, beyond which single-image inputs are insufficient to capture the complexity of multi-channel images. SMILE could be expanded to other mIF imaging modality platforms, such as CyCIF, by including such images in the training dataset and applying multi-center data normalization techniques.^52^ Third, SMILE evaluates the spatial arrangement of the tumor microenvironment but does not link this morphology directly to clinical outcomes; limited data availability and long-term patient follow-up within our dataset made a robust study of such associations impossible. Lastly, SMILE is trained on an open-weight VLM backbone rather than a frontier model due to institutional and patient privacy limitations with using frontier VLMs.

As the first conversational VLM specifically trained for mIF image analysis, SMILE is a first step toward interrogating these images with natural language. A natural next step is an end-to-end agentic workflow in which AI agents segment and phenotype the cells and calculate spatial metrics, and an LLM trained to interpret those metrics reports the results to the user, removing the need for paired image-text training. However, this framework is not yet feasible because current mIF pre-processing tools cannot run reliably without human quality control: in our cohorts, segmentation, marker-positivity thresholding, and cell type assignment each required manual intervention (Methods; Supplementary Discussion). SMILE avoids this problem at inference because curated pre-processing is needed only to create its training data; the model reads spatial organization directly from the image.

In conclusion, SMILE demonstrates that spatial metrics can be used to give mIF images their own language for analysis and hypothesis generation, reducing the need for complex image pre-processing and opening up this data modality to biomedical researchers and clinicians. We expect that new agentic systems will progress SMILE’s capabilities, while the backbone of spatial metrics as a source of analytical language will continue to underpin mIF image generative VLMs. SMILE is a key step forward in using AI-based research tools to increase accessibility of complex biomedical research assays.

## Methods

### Patient cohorts

#### DFCI-NSCLC

The development cohort comprised 589 multiplex immunofluorescence (mIF) images of non-small cell lung cancer (NSCLC) adenocarcinoma from 546 patients profiled at the Dana-Farber Cancer Institute with the ImmunoProfile^30^ study panel, which stains nuclei (DAPI), CD8 (Opal 480), PD-L1 (Opal 520), FoxP3 (Opal 570), PD-1 (Opal 620) and a tumor marker. Each image contains several pathologist-selected regions of interest (ROIs) of 1,860 × 1,396 pixels (3,328 in total, of which 3,292 contributed at least one tile after quality control). Cell segmentation and marker calling were performed by the ImmunoProfile pipeline at DFCI using the inForm (Akoya Biosciences, Marlborough, MA; RRID:SCR_019155) preprocessing software, which provided for every cell its centroid coordinates and binary positivity for tumor, CD8, FoxP3, PD-1 and PD-L1. The pixel size was 1 µm per pixel. Distances below are given in pixels, the unit in which they were computed; in DFCI-NSCLC a distance in pixels is the same number of µm.

#### Monkman-NSCLC

The external cohort was the publicly available NSCLC tissue microarray of Monkman et al. (University of Queensland; 55 patients, one core per patient, on two array blocks), imaged as 45-channel mIF stacks at 0.509 µm per pixel. We used seven channels: DAPI, CD8, PD-L1, FoxP3, PD-1, pan-cytokeratin (tumor) and Na⁺/K⁺-ATPase (membrane, for segmentation only). No Monkman-NSCLC data were used for training, model selection or cutoff definition.

### Image Processing

#### Single-cell tables

For each cell we derived a phenotype label used by the spatial statistics: tumor-positive cells were labeled tumor; cells positive for exactly one non-tumor marker took that label; cells positive for more than one non-tumor marker were represented once per marker; cells flagged as negative for all markers were labeled "other"; and the remaining 0.7% of cells in DFCI-NSCLC carried no label. The PD-L1 tumor proportion score was computed from the original binary columns rather than from this label (see below). No language annotations exist for the DFCI-NSCLC mIF cohort; we refer to the information contained in the structured data tables, that is, cell position coordinates and marker positivity, as annotations. Cell marker positivity was verified by a human for a large subset of the data.

#### Monkman-NSCLC segmentation and marker calling

Cores were segmented with Cellpose (version 3.1.1.2; model cyto3; Na⁺/K⁺-ATPase and DAPI as cytoplasm and nucleus channels; automatic diameter estimation; flow threshold 0.4; cell probability threshold 0). Mean intensity of each marker was measured within each cell mask, and a cell was called positive when its mean exceeded a per-core Otsu threshold computed on the per-cell means; a marker was declared absent from a core if fewer than 0.2% of cells would have been positive. Cells negative for all five markers were labeled "other". Segmentation parameters, marker thresholds, and resulting cell-type proportions were reviewed manually for each core. Cellpose^53^ required manual parameter tuning to segment the images accurately, marker-positivity thresholds and the image contrast on which they were applied had to be adjusted, and the resulting cell compositions were checked against biologically expected proportions before spatial metrics were calculated.

#### RGB rendering

Because the VLMs accept three-channel images, each ROI or core was rendered as an RGB composite with a fixed pseudo-color key: DAPI blue, CD8 yellow, PD-L1 red, FoxP3 green and PD-1 cyan. Each channel was linearly rescaled between its 1st and 99.5th intensity percentiles over the whole ROI (DFCI-NSCLC) or core (Monkman-NSCLC) and clipped to [0, 1] (a channel whose percentile range was below one intensity unit was set to zero), and the colored channels were summed and clipped. The tumor channel was not rendered; tumor cells are therefore visible to the models only through morphology and marker context, given that the ROIs are hand selected as tumor regions from the larger tissue.

#### Tiling and quality control

ROIs and cores were divided into 896 × 896 pixel tiles on a regular grid. Tiles were laid out without overlap from the top-left corner; where the remaining strip was at least half a tile wide (448 pixels), one further tile was placed flush with the far edge (overlapping its neighbor by at most 50%), and a narrower strip was not tiled. Each DFCI-NSCLC ROI therefore gave four candidate tiles (two columns without overlap, two rows overlapping by 396 pixels), and the right-most 68 pixel columns were not used. A tile was retained if at least 10% of its pixels were tissue (above the Otsu threshold of the maximum projection of the ROI composite), it contained at least 200 cells, and no more than 20% of its area was padding. This yielded 12,599 of 13,312 candidate tiles for DFCI-NSCLC and 214 of 220 for Monkman-NSCLC (**Extended Data Fig. 1a)**. Cell counts are reported as unique cells after removing duplicates created by tile overlap (identical ROI or core and centroid coordinates): 11,466,993 cells in DFCI-NSCLC and 135,800 in Monkman-NSCLC (**Supplementary Table 1**). All spatial metrics, text and model inputs are defined per tile.

### Spatial Metrics

We described each tile with 13 categorical labels derived from seven spatial metrics at three scales (**Supplementary Table 2; worked example for cell-cell metrics from one tile in Extended Data Fig. 2**). Cell–cell statistics were computed with MuSpAn (version 1.2.1)^37^ from the centroids of cells labeled tumor, CD8+, FoxP3+, PD-1+ or PD-L1+ (cells labeled "other" were not part of the point pattern), with the convex hull of these cells as the observation window. The metrics are established spatial statistics and clinically used scores, chosen to obtain biologically meaningful features of cellular organization at the cell-cell, neighborhood, and tissue scales; several have been associated with overall survival or treatment response in prior spatial profiling studies.^54–56^

#### Selection of the cell–cell features

The 11 cell–cell spatial metrics were chosen from 320 candidate metrics computed for every tile. Of these, 220 came from five standard statistics: the J Function of each of four marker-positive populations (CD8+, FoxP3+, PD-1+, PD-L1+) at 15 radii from 0µm to 140µm (60 features); the cross-type Ripley’s K between tumor cells and each of five populations (the four marker-positive populations and tumor cells) at 20 radii from 10µm to 200µm (100); and the topographical correlation map, the nearest-neighbor distance and the spherical contact distance for each of the four marker-positive populations, each summarized at five points of its cumulative distribution (20 each). The remaining 100 were Spatiopath features: five indices (accumulation coverage, significant accumulation, asymmetry, modified asymmetry and accumulation distance δa) for each of the 20 ordered pairs of the five cell types. We aimed to keep one interpretable, non-redundant feature for each distinct spatial property, with a cohort distribution that could be divided into three classes. Selection used only the distributions of the features across the tiles of the cohort (11,767 tiles with standard statistics; 12,599 with Spatiopath features); it did not use the data partition, any clinical variable or any model result.

For the standard statistics, Spearman correlations across tiles showed that neighboring radii or cutoff points of the same statistic and population were nearly interchangeable (median ρ between adjacent values: J Function 0.91, Ripley’s K 0.99, topographical correlation map 0.98, nearest-neighbor distance 0.88, spherical contact distance 0.89). We therefore grouped features by hierarchical clustering on 1 − |ρ| (average linkage) and by connected components at |ρ| ≥ 0.90, and checked each feature’s zero rate, entropy and bimodality (Sarle’s coefficient). The spherical contact distance was dropped: it was more redundant with the J Function and Ripley’s K (mean of each feature’s maximum |ρ| with them, 0.62) than the nearest-neighbor distance was (0.59), and the J Function already contains it as its empty-space function. From each remaining statistic we kept one radius or cutoff for two populations: J Function for FoxP3+ cells at r = 50µm and CD8+ cells at r = 70µm; Ripley’s K at r = 20µm, the scale of direct cell contact, for tumor with CD8+ cells and with PD-L1+ cells; and the topographical correlation map (CD8+ and PD-1+ cells with tumor) and the nearest-neighbor distance (CD8+ and FoxP3+ cells) at the 15th of 30 bins, which for the correlation map is the bin boundary at zero, the value expected under spatial randomness. For the J Function we used an intermediate radius (r = 50µm for FoxP3+ cells, r = 70µm for CD8+ cells) at which all three classes were populated (smallest class 18% and 15% of tiles). At r = 0, most tiles fell into a single class (83% of FoxP3+ and 71% of CD8+ tiles). Neighboring radii were highly correlated with the chosen ones (ρ ≥ 0.92 within ±10 for CD8+ and ≥ 0.94 for FoxP3+), so the result does not depend on the exact radius. The eight selected features were largely independent of one another (|ρ| between features of different statistics: median 0.16, maximum 0.38; the largest correlation, 0.64, was between the two correlation-map features).

The Spatiopath features were scored on five criteria, each scaled to [0, 1] across the 100 features and averaged with equal weight: coverage (fraction of tiles with a nonzero, non-missing value), spread across tiles (log interquartile range), distribution shape (absolute skewness and bimodality, penalized), directional asymmetry (mean relative difference between the A→B and B→A values of the same pair) and novelty (one minus the largest |ρ| with any of the 220 standard features). Features with a coverage score below 0.3 or a spread score below 0.2 were excluded, and those with a mean score of at least 0.55 were retained. The 18 retained features were all accumulation distances (δa); the other indices either scored below 0.55 or had too little spread across tiles. Of these, we kept the tumor-anchored direction for CD8+, FoxP3+ and PD-1+ cells: it was zero (no significant accumulation) in fewer tiles than the reverse direction (23% to 29%, against 43% to 58%), was nearly independent of it (ρ = 0.04 to 0.11), and asks the more natural question of how far from the tumor immune cells accumulate. Tumor-anchored accumulation of PD-L1+ cells was not used because PD-L1 is also expressed by tumor cells. The three δa features were moderately correlated with the standard statistics (largest |ρ| 0.44 to 0.50). Together with the Immune Phenotype and the PD-L1 tumor proportion score, these 11 cell–cell features make up the 13 labels.

#### J Function (same-type clustering)

The J-function, J(r) = (1 − G(r)) / (1 − F(r)), compares the nearest-neighbor distance distribution G with the empty-space function F of one cell population;^35,36^ J < 1 indicates clustering and J = 1 complete spatial randomness. J was estimated at radii from 0 to 150 in steps of 10, with the empty-space function estimated by Monte Carlo sampling (75 iterations; 50 for populations of more than 1,000 cells). We used J for FoxP3+ cells at r = 50 and for CD8+ cells at r = 70.

#### Ripley’s K (short-range tumor–immune association)

The cross-type K-function⁴⁷ between tumor cells and CD8+ cells, and between tumor cells and PD-L1+ non-tumor cells, was evaluated at r = 20 and expressed as ln[K(r)/πr²], which is 0 under spatial independence and negative when the two populations avoid each other. The statistic was computed only when both populations contained at least three cells. With the convex-hull window the edge correction failed for about a quarter of tiles, which therefore have no Ripley’s K label in the multiple-choice question sets.

#### Topographical correlation map (tissue-wide co-localization)

The topographical correlation map (TCM)^37^ between CD8+ or PD-1+ cells and tumor cells was evaluated on a 10-pixel grid (Gaussian kernel, σ = 50; radius of interest 50). Map values within [−0.3, 0.3] were binned into 30 bins and values outside this range were not counted. The label is the fraction of the binned values that were below zero (fewer tumor cells nearby than expected under spatial randomness), so that smaller values indicate stronger co-localization.

#### Nearest-neighbor distance (proximity to tumor)

For each CD8+ or FoxP3+ cell we measured the distance to the nearest tumor cell. Distances within a tile were binned into 30 equal-width bins between zero and the tile’s maximum distance, and the label is the cumulative fraction of cells in the lower half of that range (first 15 bins); larger values indicate that the marker-positive cells lie closer to tumor.

#### Spatiopath accumulation distance

Following the level-set formulation of Spatiopath^38^ (implemented for this study after the authors’ reference code), we tested for accumulation of CD8+, FoxP3+ or PD-1+ cells in 15 concentric zones of width 10 (up to a distance of 150) around tumor cells, with a one-sided test per zone against the universal threshold √(2 ln N), N = 15. The accumulation distance δa is the mean distance of target cells to the nearest tumor cell, weighted by the excess of observed over expected cells in the zone in which each cell lies and restricted to zones with significant accumulation; δa = 0 indicates that no zone showed significant accumulation.

#### Immune Phenotype (neighborhood scale)

For every cell we computed the label composition of the cell and its 10 nearest neighbors within the tile (tumor, CD8+, FoxP3+, PD-1+, PD-L1+, other and, in DFCI-NSCLC, unlabeled), square-root transformed, and clustered all cells of the cohort jointly into four cellular neighborhoods with mini-batch k-means (seed 42). Each tile was then represented by the fraction of its cells in each neighborhood (standardized across tiles) and tiles were clustered into four groups with k-means (10 initializations, seed 42). The four groups were mapped one-to-one to literature-defined immune phenotypes (immune inflamed, immune evasion, regulatory T cell-dominated and immune desert)^39–45^ by scoring each group’s mean marker proportions and ratios against the expected high and low features of each phenotype and solving the assignment with the Hungarian algorithm. The regulatory T cell-dominated and immune desert groups were merged into a single "immune suppressed" class, giving three phenotypes. Clustering and phenotype mapping are unsupervised and were fitted on all tiles of the cohort.

#### PD-L1 tumor proportion score (tissue scale)

TPS was the percentage of tumor cells in the tile that were PD-L1 positive, computed from the binary tumor and PD-L1 calls, and classified with the clinical thresholds as negative (<1%), low (1% to <50%) or high (≥50%).^46,47^ Tiles without tumor cells were not assigned a TPS.

#### Discretization

Each cell–cell statistic was converted to three ordered classes with fixed cutoffs chosen from the null expectation of the statistic, the outcome of its significance test, or the cohort distribution (**Supplementary Table 2; class distributions in Extended Data Fig. 1b**): J-function, <0.3 strong, 0.3 to <0.8 moderate and ≥0.8 weak or no clustering; Ripley’s K, ln[K/πr²] < −1.5 strong avoidance, −1.5 to < −0.5 moderate avoidance and ≥ −0.5 co-localized or random; TCM, fraction <0.10 strong, 0.10 to <0.35 moderate and ≥0.35 weak or no co-localization; nearest-neighbor distance, cumulative fraction <0.40 (CD8+) or <0.35 (FoxP3+) sparse, ≥0.75 or ≥0.70 dense, and typical otherwise; Spatiopath, δa = 0 no accumulation, 0 < δa ≤ 50 proximal and δa > 50 distal accumulation. A label was recorded as not evaluated when a required population was absent from the tile (or, for Ripley’s K, had fewer than three cells), when the J-function was 0 (typically one or two cells of the type) and when K was 0 (no tumor–marker pair within the radius). No minimum cell number was otherwise imposed, so the TCM and nearest-neighbor labels of tiles with very few marker-positive cells are determined by one or two cells. Cutoffs were fixed before model training; their influence was assessed in a sensitivity analysis (below).

### Data Partition

Patients were randomly assigned to training (382 patients), validation (109) and test (55) sets in a 70:20:10 ratio (seed 42), and all tiles of a patient followed that patient (**Extended Data Fig. 1a**). The same partition was used for every model in this study (SMILE, SMILE-MCQ, the alternative backbones, the vision-only models and the sensitivity analysis). The validation set was used for checkpoint selection and the test set only for the reported results.

### Language Training Corpus

#### Fact layer

Each tile’s labels were rendered as deterministic fact sentences from a fixed, manually reviewed lexicon: one sentence per evaluated label, an explicit "not evaluated" sentence for Ripley’s K and J-function labels that could not be computed (other missing labels were omitted from the record), and up to five rule-based sentences relating two labels. The fact record is the ground truth for both corpus generation and evaluation. The numerical TPS value does not appear in the training text (the class is retained), because the tumor channel is not rendered and a percentage cannot be read from the image; for the basic summaries, which had been generated with the value in the fact sentence, the value was removed from the generated text by rule-based substitution.

#### Required Facts

Unconstrained generation from a full fact record tends to lead to generated text that restates the most prevalent findings, which would under-represent the minority classes of the cell-cell metric labels (**Supplementary Table 3**). Each generation call therefore carried an explicit assignment in its prompt (**Supplementary Note 1**), and each accepted text contained a required set: a subset of the tile’s facts that the generated text had to state with the correct class. For basic summaries, the required set was fixed before generation and written into the prompt: the Immune Phenotype, the PD-L1 TPS class, and the two evaluated cell-cell facts whose classes were rarest in the cohort (largest -log_2_ class frequency, with frequencies fixed from 12,599 tiles; fewer when a tile had fewer than two evaluated cell-cell facts. This preferentially places minority classes in the training text. For Q&A, the generator was assigned to create questions with a topic focus, per tile, from eight options: each of the seven label families (Ripley’s K, J Function, Spatiopath, TCM, NND, Immune Phenotype, PD-L1 TPS) or a cross-family relationship between two families drawn at random (for example, short-range tumor contact and PD-L1 status). The question had to address this topic focus, and the required set was the facts the generator cited in support of its answer. For multi-turn conversations, two or three topic focus labels were drawn uniformly without replacement from the tile’s evaluated spatial metrics, and each had to be cited in at least one turn. The required set of each turn was the facts cited in that turn. Not-evaluated labels were never required in basic summaries. In Q&A and conversations, a not-evaluated label could be cited only by the model declining, that is, by stating that the measurement was unavailable rather than assigning it a class, and it was scored on that decline. Conversations assigned an unanswerable question had to contain a decline, and in half of those on tiles with a not-evaluated label, that label replaced on of the focus labels. Facts outside the required set could be stated and were scored if they did arise. The resulting distribution of required facts over labels and classes, compared with tile-level prevalence, is given in **Supplementary Table 15**.

#### Text generation

GPT-5.6 Terra^48^ (Azure OpenAI Service; reasoning effort "none"; no sampling temperature set; up to three attempts per tile) wrote three types of text from the fact sentences without access to the image. (1) *Basic summary*: a two- to four-sentence description that must state the immune phenotype, the TPS class and the two cell–cell facts whose classes are rarest in the cohort (ranked by −log₂ of class frequency), in one of four writing styles and three target lengths. (2) *Complex Q&A*: one question and a three- to six-sentence answer on an assigned focus (one of the seven metric families or a cross-metric question), in one of five styles and four researcher personas, returned with the list of facts the answer relies on. (3) *Multi-turn conversation*: three to five question–answer turns (questions of one to three sentences, answers of two to five) between a researcher persona and the assistant on two or three assigned labels, with one of four conversational moves and three of six hand-written exemplars supplied as few-shot examples; 6% of conversations (708 of 11,941) were assigned a question about a not-evaluated label so that the assistant states that the measurement is unavailable. Q&A pairs and conversations were generated for the 12,483 tiles with an accepted basic summary. In the Q&A and multi-turn formats the assistant was instructed to describe biology rather than methods: answers could not name metrics or software or state analysis radii as findings. Prompts are given in **Supplementary Note 1**. GPT-5.6 Terra was used as a general-purpose frontier LLM compatible with the Dana-Farber Cancer Institute’s enterprise licensure.

#### Verification

Every generated text was checked by round-trip extraction: a second GPT-5.6 Terra call read only the generated text and, for each label in the tile’s fact record, returned one of the label’s three classes, "not evaluated" or "missing" under a strict JSON schema. Extracted classes were compared with the fact record by exact match. A text was accepted only if every fact it was required to state was extracted with the correct class (recall) and no label was extracted with an incorrect class (precision); omission of non-required facts was permitted. A required fact was *omitted* if the verifier returned “missing” for it. Any omitted or misstated required fact caused rejection and regeneration, which is how the required set was enforced. Multi-turn conversations were verified turn by turn. Q&A and multi-turn texts additionally passed rule-based checks (Q&A: answer length, prohibited vocabulary, no analysis radius stated as a finding and cited labels present in the fact record; multi-turn conversations in addition: number of turns, question and answer length per turn, every assigned label cited, declining rather than answering when a cited label was not evaluated, and no mention of unmeasured cell types or clinical outcomes outside a declining turn). Texts failing after three attempts were discarded. The corpus contained 12,483 basic summaries, 12,214 Q&A pairs and 11,941 conversations (99.1%, 97.8% and 95.7% of tiles attempted; **Extended Data Fig. 3a**).

#### Verifier audit

The verifier was audited with adversarial inputs produced by the same prompts: texts generated from a fact record in which one required class had been changed (recall audit), texts forced to state a class the tile did not support (contradiction audit), texts generated under a longer length target (padding audit) and, for conversations, questions about not-evaluated labels (decline audit). The false-accept rate was 0 of 300, 1 of 193 and 0 of 200 in the recall audits and 0 of 199, 1 of 150 and 0 of 150 in the contradiction audits for basic summaries, Q&A and conversations, respectively, and the generator declined appropriately in 99 of 100 decline trials (Extended Data Fig. 3 and Supplementary Table 4). For basic summaries the audit was repeated after the TPS value had been removed from the fact sentences; the audit run before generation gave 1 of 300 and 1 of 200 false accepts. Agreement between the verifier and human readers on model-generated text was not measured.

### SMILE training

SMILE was obtained by supervised fine-tuning of Lingshu-I-8B^26^ on the union of the three text types for the training patients (25,759 image–text records: 8,774 summaries, 8,580 Q&A pairs and 8,405 conversations). The model received the RGB tile, a system prompt specific to the text type and the researcher’s question (for basic summaries, one of 20 fixed question stems); the loss was computed on assistant tokens only, including every assistant turn of a conversation. Each 896 × 896 tile was encoded as five 448 × 448 sub-images (a 2 × 2 grid and a thumbnail; 1,280 image tokens). We used quantized low-rank adaptation (QLoRA)^49^: the base model was loaded in 4-bit NF4 precision with double quantization and bfloat16 computation, and rank-16 adapters (α = 16, dropout 0.05) were added to all linear layers of the language model, vision encoder and projector, with token embeddings and the output head frozen. Training used AdamW (learning rate 5 × 10⁻⁵, linear decay after 3% warm-up, no weight decay, gradient clipping at 0.3), an effective batch size of 32 (8 × 4 accumulation steps), a maximum sequence length of 3,072 tokens, two epochs (1,610 steps) and seed 42. Validation loss was computed every 100 steps on 600 validation records (the first 200 of each text type) and the checkpoint with the lowest loss (step 1,600) was retained (**Supplementary Fig. 1a**).

### Evaluation of generated text

#### Generation

For each test tile, SMILE and the unmodified Lingshu-I-8B model (zero-shot) were given the same image, system prompt and question and decoded greedily (maximum 256 new tokens). Multi-turn conversations were scored per assistant turn, with the reference conversation history supplied as context. The DFCI-NSCLC test set comprised 1,254 basic summaries, 1,230 Q&A items and 4,656 conversation turns from 55 patients.

#### Fact-level scoring

Each response was passed to the verifier described above, which never saw the ground truth, and the extracted classes were compared with the tile’s fact record. A stated class was correct if it matched the fact record and incorrect otherwise; stating a class for a Ripley’s K or J-function label that was not evaluated for that tile counted as incorrect (other labels without a value were not scored); labels not mentioned were not counted as assertions. A response stating that an evaluated label could not be assessed was not counted as an assertion; if the label was required, it counted as not recalled. The required facts of a prompt were those its reference text had been required to state (the selected facts for basic summaries, the cited facts for Q&A, and the facts cited in that turn for conversations), excluding not-evaluated labels. For each metric family, text type and model we pooled counts over the test set and computed precision (correct assertions / all assertions), recall (required facts stated correctly / required facts) and F1 score. True negatives are undefined for free text, so accuracy over all 13 labels was not used.

We defined recall against the reference text for two reasons. First, recall requires a definition of the facts a complete answer should contain, and the full fact record does not provide one: the reference texts addressed only 32.5% to 41.6% of the labels with a class in each tile (**Supplementary Table 16c**), so recall over every fact in the record would penalize a correct answer for not stating facts its prompt did not ask about. The reference text for the same prompt defines what that prompt asks for: for Q&A and multi-turn conversations, its required facts are the facts that answer the question asked; for basic summaries, they follow the selection rule described above. Second, a model that says little or nothing about the spatial metrics would otherwise be indistinguishable from an informative one: precision alone does not penalize silence. Required-set recall measures whether a response states the findings its prompt calls for. Precision was not restricted to the required facts: every stated class, for any of the 13 labels, was checked against the fact record. As a control, the reference texts themselves were scored with the same procedure (F1 0.965 to 1.00 across families and text types in DFCI-NSCLC and 0.979 to 1.00 in Monkman-NSCLC; **Extended Data Fig. 3**).

#### Reference-free scoring

Because required-set recall also rewards agreement with the reference text’s choice of facts, which a model without fine-tuning cannot know, we additionally scored the same extractions without reference to the required facts (**Supplementary Table 16**). Only facts a model stated were scored, against the tile’s fact record; omitted facts did not enter the score. A stated fact was a class stated for a label, or a statement that a label could not be assessed although the tile had a class (scored as incorrect); a correct statement that a not-evaluated label could not be assessed was not scored. We report the accuracy of stated facts (correct stated facts / stated facts) and a stated-fact F1 score: for each label and class, F1 = 2TP / (2TP + FP + FN), where TP is a correct statement of the class, FP a statement of the class when the tile had another class or the label was not evaluated, and FN a statement of another class (or "could not be assessed") when the tile had the class, averaged without weights over the label–class combinations with at least one stated fact, so that always stating the most common class is not rewarded. Because the two models state different numbers and kinds of facts, we also compared them on the facts both stated in the same response (Supplementary Table 16b). To quantify how much each model said, we counted, per response, the scored statements and the correct statements, the fraction of responses with no statement about any of the 13 labels, and the fraction of required facts the response addressed at all; recall is the product of the fraction of required facts addressed and the accuracy on those facts, and the remaining required facts were classified as omitted or misstated (**Supplementary Table 16c**).

#### Statistics

Confidence intervals are 95% percentile intervals from 2,000 bootstrap resamples of patients. SMILE and zero-shot F1 were compared within each cohort with a two-sided paired permutation test in which the two models’ per-patient counts were exchanged at random (10,000 permutations), adjusted with the Benjamini–Hochberg procedure across the 24 comparisons of a cohort (seven families and all families pooled, in three text types). The reference-free stated-fact F1 and accuracy were compared in the same way, both on all stated facts and on the facts stated by both models. F1 values between cohorts were compared with a two-sided permutation test of the cohort label across patients (10,000 permutations), adjusted across 27 comparisons (the same, plus the five cell–cell families pooled).

#### Example conversation

The tile shown in Fig. 2 was selected to illustrate agreement between SMILE and the reference. Among the 1,179 test conversations with at least two turns, we retained those in which SMILE’s first two replies stated every finding required of the reference with the correct class and no class that contradicted the measurements (11 conversations), contained a correct statement about each of TCM, Spatiopath and Ripley’s K (4), and whose tile held at least 30 CD8+ cells (3); the tile with the most CD8+ cells was used.

### SMILE-MCQ

#### Question sets

Each label was posed as a three-option multiple-choice question about the tile, with the marker color key and the three class names written out as answer options without letters (question templates in Supplementary Note 1). The nearest-neighbor questions ask about the spacing of marker-positive cells, whereas the label measures their proximity to tumor (see "Spatial metrics"); accuracy for this family should be read as prediction of the label. Questions were taken from question pools that had been built before the patient partition was fixed and were re-partitioned according to it. In these pools, immune phenotype questions had been downsampled to equal class sizes, TPS questions to a ratio of at most 2:1 between the largest and smallest class, and each cell–cell feature to at most 3:1; cell–cell questions were available for 511 of the 546 patients (49 of the 55 test patients). For training, each cell–cell feature was further reduced to the size of its smallest class and each family capped at 4,000 questions, giving 30,838 training questions (4,010 phenotype, 6,828 TPS and 4,000 for each of the five cell–cell families). The test set comprises every pooled question of the 55 test patients for immune phenotype (505 questions) and TPS (1,027); for each cell–cell family at most 1,500 questions were drawn in rotation across feature-by-class strata (Ripley’s K, all 1,216 questions). The test set contained 8,748 questions; its class distribution differs from that of the test tiles (**Supplementary Table 3**).

#### Training

One adapter was trained on all seven question families with the QLoRA configuration used for SMILE, except that the learning rate was 2 × 10⁻⁴, token embeddings and the output head were trainable, the order of the answer options was permuted during training with the correct option appearing equally often in each position, and the target was the text of the correct option. Models were trained for five epochs (4,820 steps) with validation loss computed every 200 steps on 100 validation questions per family; the checkpoint with the lowest validation loss was retained (step 1,800 for Lingshu-I-8B). The Lingshu-I-8B adapter is referred to as SMILE-MCQ. MedGemma 1.5 4B³⁷ and Gemma 4 E4B were fine-tuned with the identical recipe (maximum sequence length 2,048 tokens and 256 image tokens per tile; best checkpoints at steps 3,600 and 2,200; **Supplementary Fig. 1b-d**). The three base models were chosen to separate two effects. Gemma 4, a domain agnostic VLM, and MedGemma 1.5, a medical-domain pretrained VLM, were both developed by Google and have similar architectures, allowing a comparison of the effect of medical-domain pretraining; Lingshu-I-8B is a medical-domain pretrained model with a different architecture than MedGemma, enabling a comparison of how architecture influences performance given similar medical-domain pretraining.

#### Scoring

Each test question was presented three times, once under each cyclic rotation of the answer options, and decoded greedily (maximum 64 new tokens). A response was mapped to an option when it contained the text of exactly one option (case-insensitive, whitespace-normalized); other responses were treated as unanswered. The prediction for a question was the majority vote of the three presentations, and questions without a majority answer were scored as incorrect. Zero-shot performance of the three base models was measured with the same prompts and procedure without an adapter. Because class frequencies differ between families and cohorts, we report balanced accuracy (the mean of the three per-class recalls; 0.33 for any constant answer), together with per-class precision and recall.

#### Statistics

Confidence intervals are 95% percentile intervals from 2,000 patient-level bootstrap resamples (one resample shared across families). Balanced accuracy was compared with chance by a patient-level bootstrap test (5,000 resamples) and by permuting labels (10,000 permutations), with Holm adjustment across the seven families. Balanced accuracy in the two cohorts was compared with a two-sided permutation test of the cohort label across patients (10,000 permutations; Holm adjusted across families), with 95% confidence intervals of the difference from independent patient bootstraps in each cohort (2,000 resamples).

### External Validation

Monkman-NSCLC tiles were processed with the same rendering, tiling, spatial metric and fact-layer code as DFCI-NSCLC, with the same radii in pixels, except that Ripley’s K used the convex-hull window throughout. The tile size and the radii were not rescaled for the smaller pixel size of Monkman-NSCLC (0.509 µm per pixel, against 1 µm per pixel in DFCI-NSCLC): an 896-pixel tile is 896 µm wide in DFCI-NSCLC and about 456 µm wide in Monkman-NSCLC, and a radius of 20 pixels is 20 µm and about 10 µm, respectively. Cell–cell and TPS classes were assigned with the DFCI-NSCLC cutoffs. Immune phenotypes were obtained by applying the neighborhood clustering and phenotype mapping to the Monkman-NSCLC tiles alone. All 214 tiles were used as test data without class balancing (2,325 questions). SMILE-MCQ and SMILE were applied without retraining, as were the fine-tuned MedGemma 1.5 and Gemma 4 multiple-choice models and the three zero-shot base models (**Extended Data Fig. 8**). For free-text evaluation, reference texts, questions and required facts were generated for Monkman-NSCLC with the same prompts and verification (212, 194 and 201 accepted summaries, Q&A pairs and conversations), and responses of SMILE and zero-shot Lingshu-I-8B were scored as above. One core corresponds to one patient, so patient-level resampling is equivalent to resampling cores.

### Vision-only models and Abundance Baseline

To estimate how much of each label can be predicted from the image without a language model, we adapted three vision encoders, DINOv2 ViT-L/14 (natural images), H-Optimus-1 (hematoxylin and eosin histopathology)^51^ and the ViT-B/16 image encoder of the CONCH vision-language model (histopathology image–caption pairs)^57^, to predict the 13 labels directly. Each 896 × 896 tile was divided into 16 non-overlapping 224 × 224 crops (no augmentation); each crop was represented by the concatenation of the class token and the mean patch token, and the 16 crop representations were averaged. For CONCH, each crop was resized to the encoder’s native 448 × 448 input (bicubic interpolation) and normalized as in its published preprocessing; only the image trunk was used, without the attentional pooling layers or the text encoder. A multi-task head of linear layers predicted the 12 ordered labels with conditional ordinal regression (CORN)^58^ and the immune phenotype with a softmax classifier; tiles contributed only to the labels evaluated for them, and classes were weighted by inverse frequency (capped at 10). Encoders were adapted with LoRA (rank 32, α = 32, dropout 0.05, on the attention and feed-forward linear layers of every block; AdamW with weight decay 0.01; learning rate 1 × 10⁻⁴ for the adapters and 1 × 10⁻³ for the heads; 5% warm-up followed by cosine decay; batch size 4 tiles; gradient clipping at 1.0) for up to 10 epochs, stopping when the mean validation AUROC over the 13 labels had not improved for four epochs. The *Abundance Baseline* used the same heads (30 epochs, learning rate 1 × 10⁻³, batch size 32) on 11 composition features per tile (total cell count and the count and fraction of tumor, CD8+, FoxP3+, PD-1+ and PD-L1+ cells, standardized with training-set statistics) and no spatial information. These models were trained on all labeled tiles of the 382 training patients (8,863 tiles, at their natural class distribution), selected on the 109 validation patients and evaluated on the same test questions as SMILE-MCQ, taking the class with the highest predicted probability. Training stopped after 8 (DINOv2), 7 (H-Optimus-1) and 9 (CONCH) epochs, and the weights of the fourth, third and fifth epoch, respectively, were used. Differences in balanced accuracy, from the abundance baseline and between SMILE-MCQ and each encoder, were assessed with a paired patient-level bootstrap (2,000 resamples; two-sided P values from the bootstrap distribution, not adjusted for multiple comparisons).

### Boundary-proximity and cutoff-sensitivity analyses

#### Alternative cutoffs

To test whether results depend on where class boundaries were placed, we defined three alternative sets of cutoffs for the 11 cell–cell features: every cutoff moved down (S1) or up (S2) by 10 percentage points of prevalence among training-patient tiles, and equal-frequency tertiles (S3). For Spatiopath the δa = 0 class was left unchanged and only the upper cutoff was moved (by 10 percentage points of the non-zero values in S1 and S2, and to their median in S3). The published cutoffs are denoted S0.

#### Models

Five adapters were trained with the SMILE-MCQ recipe on all seven question families: two with S0 labels (seeds 42 and 1,337) and one each with S1, S2 and S3 labels (seed 42). Training sets had identical composition across schemes (27,743 questions; class counts per cell–cell feature fixed to the smallest count across schemes), and phenotype and TPS questions were identical. Each adapter was scored on every cell–cell question of the test patients (10,639 questions) labeled under its own scheme.

#### Cutoff sensitivity

For each feature and alternative scheme, the baseline S0 adapter and the alternative adapter were compared on the test questions whose class was the same under both schemes, so that differences reflect the model rather than a change in the test labels. The difference in balanced accuracy was assessed with a paired patient-level bootstrap (2,000 resamples; two-sided P value from the bootstrap distribution, not adjusted for multiple comparisons). The second S0 adapter provides the variation attributable to the random seed alone (**Extended Data Fig. 10b–d**).

#### Boundary proximity

Using the baseline S0 adapter of this analysis (not the SMILE-MCQ adapter of Table 1, from which it differs in the composition of its training set), each test question was assigned the distance of its tile’s continuous value from the nearest cutoff, expressed in percentage points of the test-set distribution of that feature. Error rates were compared between tiles more than 20 points from any cutoff (clear-cut) and tiles within 10 points of a cutoff (borderline). Tiles with δa = 0 were excluded from this comparison because that class is defined by a significance test rather than a cutoff.

### Shuffled-image control

To verify that SMILE-MCQ answers depend on the image, each test question was paired with the tile of a different patient drawn from the questions of the same feature (seed 42), keeping the question text and options unchanged, and scored as above. Answers were evaluated both against the label of the original tile and against the label of the substituted tile. Cell–cell questions use one wording per feature, so for these families the substituted input is identical to the substituted tile’s own question, and the control measures how far the answers are determined by the image rather than by the identity of the question; phenotype and TPS questions use several wordings (**Extended Data Fig. 10a; Supplementary Table 14**).

### Software and compute

Models were trained and evaluated with PyTorch 2.11, Transformers 5.5, TRL 0.29, PEFT 0.18 and bitsandbytes 0.49 on single NVIDIA H200 or H100 GPUs. Spatial statistics used MuSpAn 1.2.1, NumPy, SciPy and scikit-learn. Training took about 9 GPU-hours for SMILE and 19 GPU-hours for SMILE-MCQ.

## Data availability

The DFCI-NSCLC multiplex immunofluorescence images, cell tables, and associated clinical data were generated at Dana-Farber Cancer Institute under an IRB approved protocol. They are not publicly available because they contain patient-derived information protected under the terms of patient consent and institutional data governance. The Monkman-NSCLC external validation cohort is available from https://doi.org/10.48610/73b218c.^45^

## Code availability

Code for spatial metric computation, conversation generation (including all LLM system prompts), fact-level verification, model training and evaluation, and SMILE and SMILE-MCQ model weights will be released upon publication.

---

**Extended Data Fig. 1.**
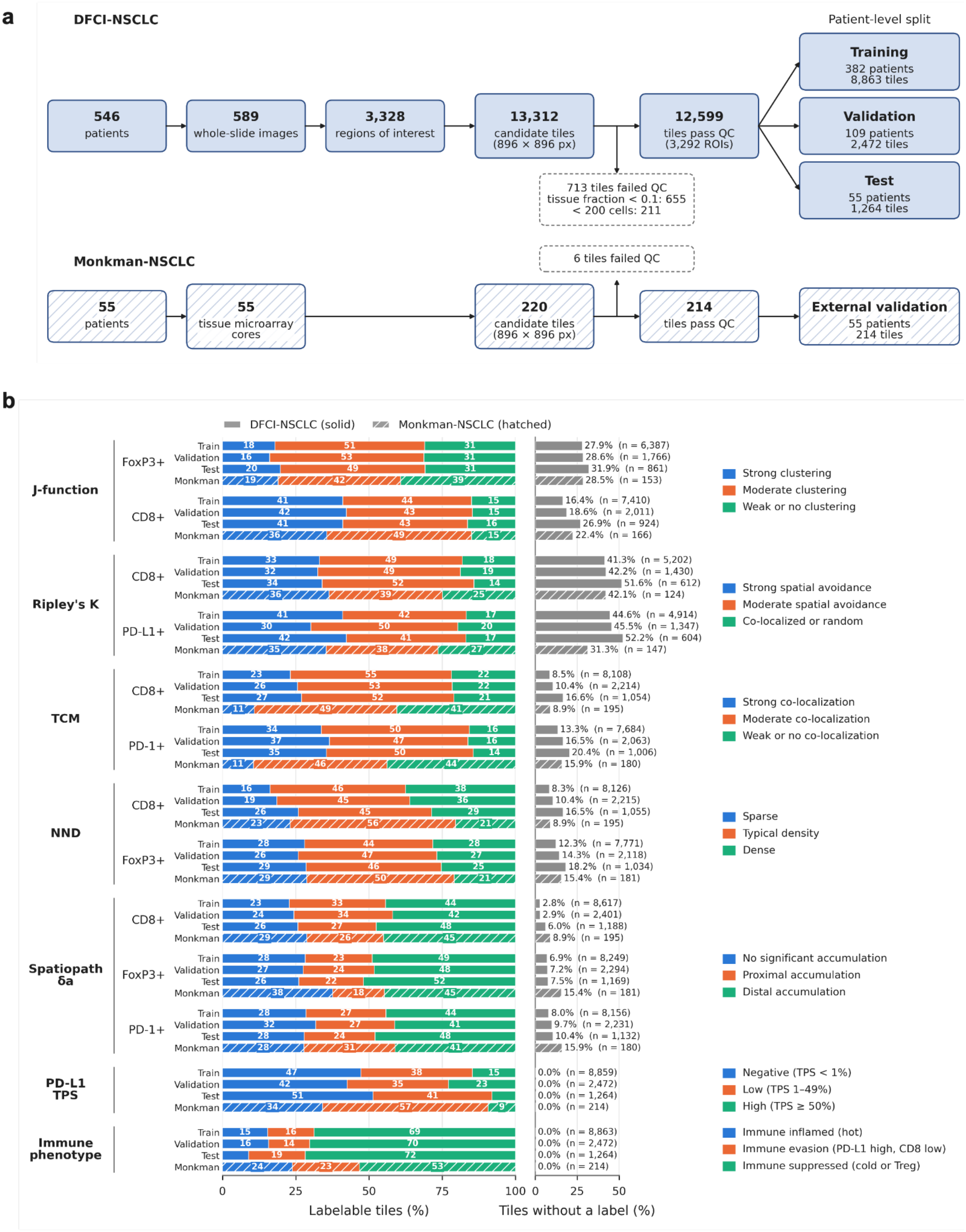
Cohort flow and class distribution of the 13 spatial labels. **a)** Flow of the two cohorts from patients to quality-controlled tiles. In DFCI-NSCLC, 589 whole-slide images from 546 patients contained 3,328 regions of interest (ROIs), each divided into a 2 × 2 grid of 896 × 896 pixel tiles with up to 50% overlap (13,312 candidate tiles). Tiles with a tissue fraction below 0.1 (655 tiles) or fewer than 200 cells (211 tiles; 153 failed both criteria) were removed, leaving 12,599 tiles from 3,292 ROIs. Patients were assigned once to training (382 patients, 8,863 tiles), validation (109 patients, 2,472 tiles) and test (55 patients, 1,264 tiles) sets, which are shared by SMILE and SMILE-MCQ; all tiles of a patient are in the same set. In Monkman-NSCLC, one tissue microarray core from each of 55 patients gave 220 candidate tiles, of which 214 passed the same quality control (QC); this cohort was used only for external validation. Solid boxes, DFCI-NSCLC; hatched boxes, Monkman-NSCLC; dashed boxes, tiles removed by QC. **b)** Class distribution of each of the 13 labels (11 cell–cell features, PD-L1 tumor proportion score (TPS) and immune phenotype) in the DFCI-NSCLC training, validation and test sets (solid bars) and in Monkman-NSCLC (hatched bars). Colored bars show the percentage of labeled tiles in each of the three classes of a label (key at right; numbers are percentages, shown when at least 9%). Gray bars show the percentage of QC-passed tiles in the set that have no label, with the number of labeled tiles in parentheses; denominators are 8,863, 2,472, 1,264 and 214 tiles. A tile has no label for a cell–cell feature when the marker-positive population is absent or too sparse for the statistic (J-function and Ripley’s K values of zero are excluded), when the statistic was not returned, or, for the J-function, Ripley’s K, TCM and NND labels of DFCI-NSCLC, when the tile is absent from the metric table from which the question sets were built (832 tiles; Methods). PD-L1 TPS is undefined for tiles without tumor cells (four DFCI-NSCLC tiles). Distributions are those of all labeled tiles under the published class cutoffs (**Supplementary Table 2**), before the class balancing and size caps applied when the training and test question sets were built. TCM, topographical correlation map; NND, nearest-neighbor distance from marker-positive cells to tumor cells; δa, accumulation distance. No statistical test was applied.

**Extended Data Fig. 2.**
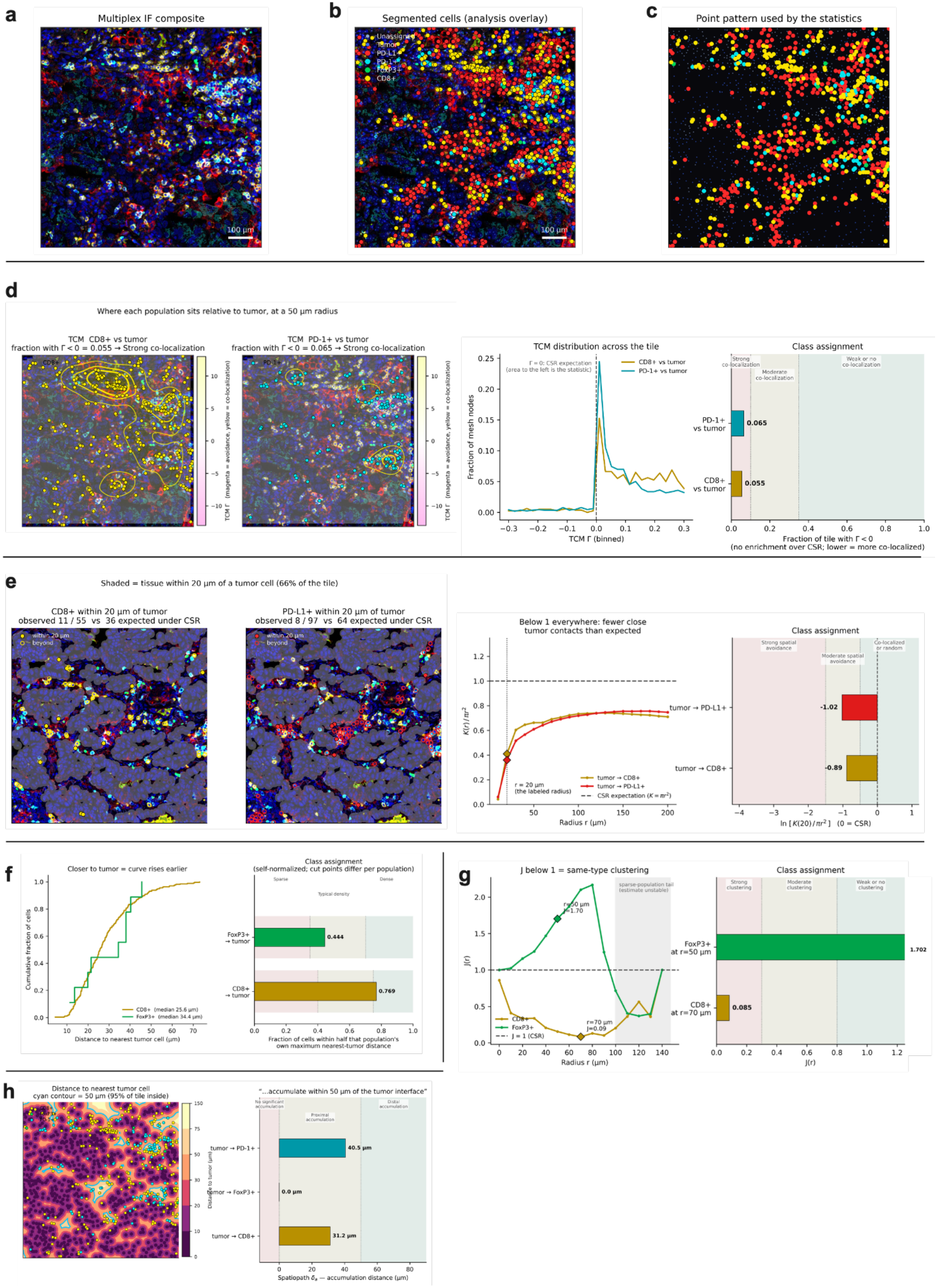
Example computations of cell-cell metrics on one tile. The tile of Fig. 2b–d (a test DFCI-NSCLC cohort patient; 2,054 cells: 636 tumor, 445 CD8+, 231 PD-1+, 17 FoxP3+ and PD-L1+ cells on tumor and non-tumor cells). In the class-assignment plots the shaded bands are the three classes of each label, separated at the published cutoffs (**Supplementary Table 2**), and bars give the value of this tile. **a)** RGB composite shown to the models: DAPI, blue; CD8, yellow; PD-L1, red; FoxP3, green; PD-1, cyan. **b)** Cell centroids, the point pattern from which every statistic is computed overlaid on the RGB composite image; marker-positive cells are drawn in the color of their marker. **c)** Cell centroids, the point pattern from which every statistic is computed; marker-positive cells are drawn in the color of their marker. **d)** Topographical correlation map (TCM) of CD8+ cells (left) and PD-1+ cells (right) relative to tumor cells, overlaid on the composite; yellow contours, positive correlation (co-localization). Distribution of the TCM value over the map (30 bins between −0.3 and 0.3). The label is the fraction of the binned values below zero: 0.055 for CD8+ and 0.065 for PD-1+ cells, both strong co-localization; cutoffs 0.10 and 0.35, lower values meaning stronger co-localization. **e)** Cross-type Ripley’s K between tumor cells and CD8+ or PD-L1+ cells, shown as K(r) / πr² (1 under CSR). The labels use ln(K(20) / π20²): −0.89 for CD8+ and −1.02 for PD-L1+ cells (both moderate spatial avoidance; cutoffs −1.5 and −0.5). What K at r = 20 counts: tissue within 20 of a tumor cell is shaded; marker-positive cells inside it (filled symbols) are fewer than expected under CSR. **f)** Nearest-neighbor distance (NND) from each CD8+ or FoxP3+ cell to the closest tumor cell, as a cumulative distribution. The label is the fraction of cells whose distance is below half of the largest distance observed for that population in the tile: 0.77 for CD8+ (dense; cutoffs 0.40 and 0.75) and 0.44 for FoxP3+ cells (typical; cutoffs 0.35 and 0.70). **g)** J-function, J(r) = (1 − G(r)) / (1 − F(r)), where G is the nearest-neighbor distance distribution of one cell population and F its empty-space function; J = 1 under complete spatial randomness (CSR; dashed line) and J < 1 indicates clustering. The labels use J at r = 50 for FoxP3+ cells (1.70, weak or no clustering) and r = 70 for CD8+ cells (0.09, strong clustering); cutoffs 0.3 and 0.8. Gray area, radii at which the estimate is unstable for sparse populations. **h)** Spatiopath accumulation distance δa. Left, distance from every position to the nearest tumor cell, drawn as discrete distance shells, with CD8+, FoxP3+ and PD-1+ cells overlaid; cyan contour, 50. Right, δa, the distance from tumor cells at which a population accumulates significantly: 31.2 (CD8+) and 40.5 (PD-1+), both proximal accumulation (0 < δa ≤ 50), and 0 for FoxP3+ cells (no significant accumulation).

**Extended Data Fig. 3.**
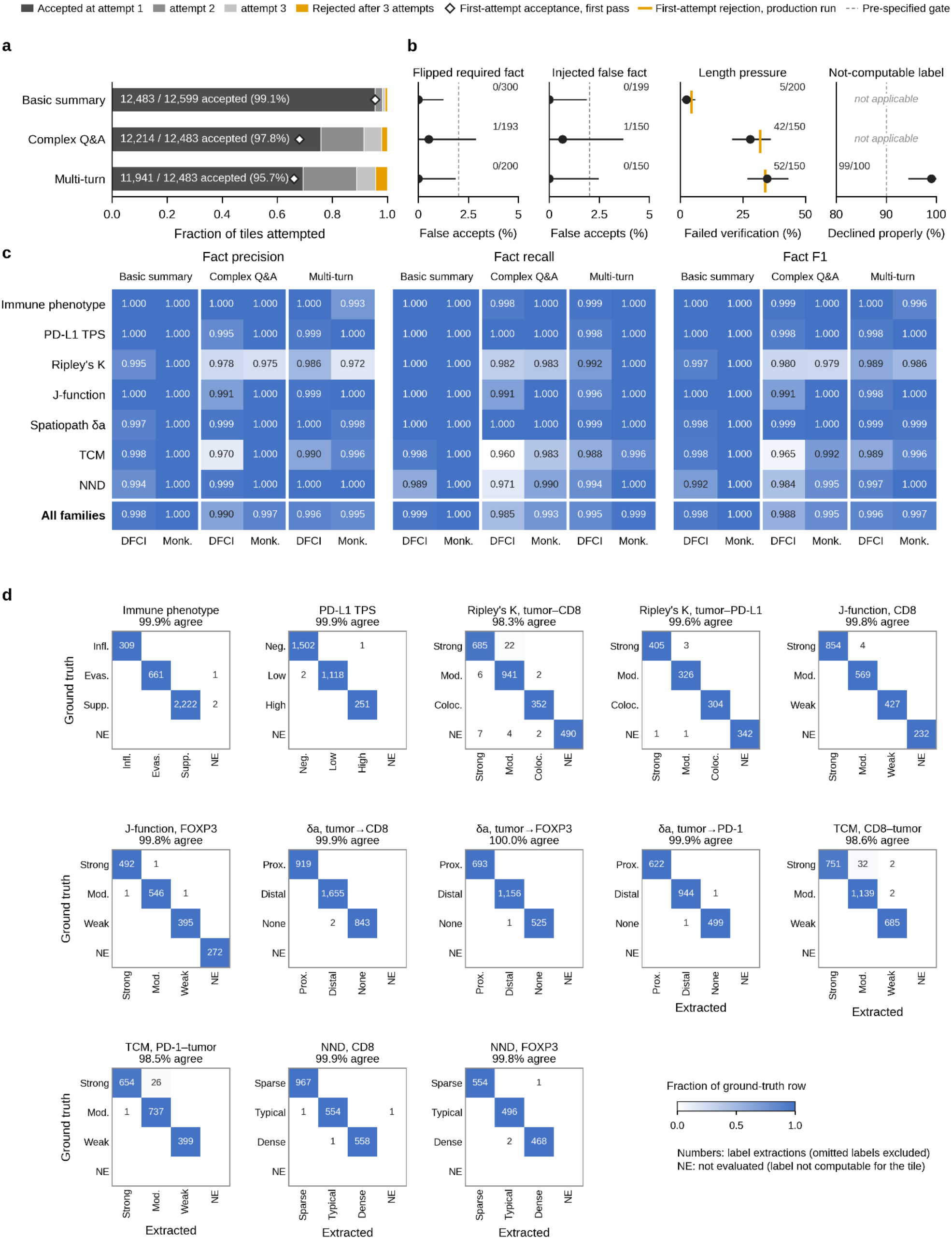
Validation of the GPT-5.6-Terra training corpus and accuracy of the verifier. **a)** Fraction of tiles for which a generated text passed verification, by text type and by the attempt (of at most three) that produced the accepted text; orange, tiles rejected after three attempts and dropped from the corpus. Basic summaries were attempted for all 12,599 quality-controlled tiles, complex Q&A and multi-turn conversations for the 12,483 tiles with an accepted basic summary. Tiles of the complex Q&A and multi-turn runs that were rejected or not reached in an earlier pass were queued again with three new attempts, and the attempt number refers to the pass that produced the accepted text. Diamonds, first-attempt acceptance in the first pass over the corpus **b)** Adversarial audits of the verifier with the production prompts. Flipped required fact: one required fact was changed to another class before generation and the text was verified against the unmodified facts. Injected false fact: a false class of a non-required label was added to the required facts. In both audits an accepted text is a false accept (dashed line, pre-specified gate of 2%). Length pressure: texts generated from unmodified facts under a longer length target; shown is the fraction that failed verification, next to the first-attempt rejection rate of the production run (orange). Not-computable label (multi-turn only): conversations forced to ask about a label that could not be computed for the tile; shown is the fraction in which the first generated conversation declined to assert a class (gate, 90%). A class was fabricated for that label in 3 of the 100 trials, and all three were rejected by verification. Points, observed proportions (k/n printed); lines, exact (Clopper–Pearson) 95% confidence intervals. **c)** Fact precision, recall and F1 of the accepted reference texts of the two test sets when re-extracted by the verifier, by label family and text type, for DFCI-NSCLC (55 held-out patients; 1,254 basic summaries, 1,230 complex Q&A answers and 4,656 conversation turns) and Monkman-NSCLC (55 patients; 212, 194 and 785). These values are the ceiling of the fact-check metrics used for SMILE. **d)** Extracted class against ground-truth class for each of the 13 labels in the DFCI-NSCLC reference texts (three text types pooled; n = 29,648 label extractions; labels a text did not mention are excluded). Color, fraction of the ground-truth row; numbers, extractions; NE, not evaluated (the label could not be computed for the tile). In total 99.5% of extractions equal the ground truth (Monkman-NSCLC: 4,797 of 4,820, 99.5%; Source Data).

**Extended Data Fig. 4.**
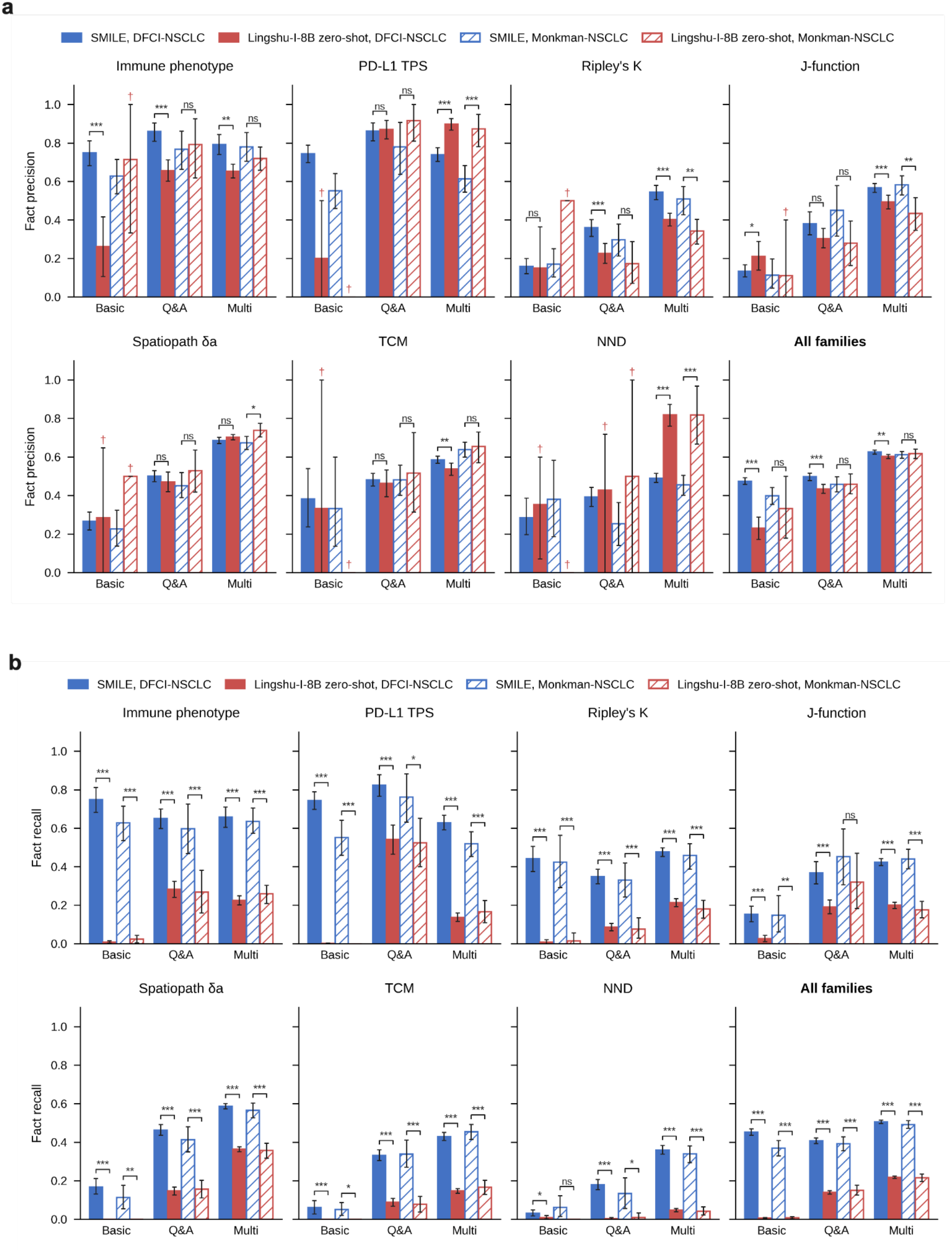
SMILE precision and recall across spatial metrics and conversation types. **a)** Fact precision (correct asserted facts / asserted facts) and **b)**, fact recall (required facts stated without contradiction / required facts) of SMILE (blue) and zero-shot Lingshu-I-8B (red) by label family and text type (basic summary, complex Q&A, multi-turn conversation), on the DFCI-NSCLC test set (solid bars; 55 patients; 1,254 basic summaries, 1,230 complex Q&A answers, 4,656 conversation turns) and on Monkman-NSCLC without retraining (hatched bars; 55 patients; 212, 194 and 785). Facts were extracted from each response by the verifier and compared with the measured class of each label; counts are pooled over responses, and asserting a class for a label that could not be computed counts as a wrong assertion. "All families" pools the seven families. Error bars, 95% confidence intervals from a patient bootstrap (2,000 resamples). Brackets, SMILE versus zero-shot within cohort and text type: two-sided patient-level paired permutation test (10,000 sign flips), Benjamini–Hochberg adjusted across the 24 comparisons of each metric and cohort; *** p < 0.001, ** p < 0.01, * p < 0.05, ns, not significant. †, precision estimated from fewer than 20 asserted facts (zero-shot only); no bracket is drawn for these comparisons. Numbers of asserted and required facts per bar are in the Source Data.

**Extended Data Fig. 5.**
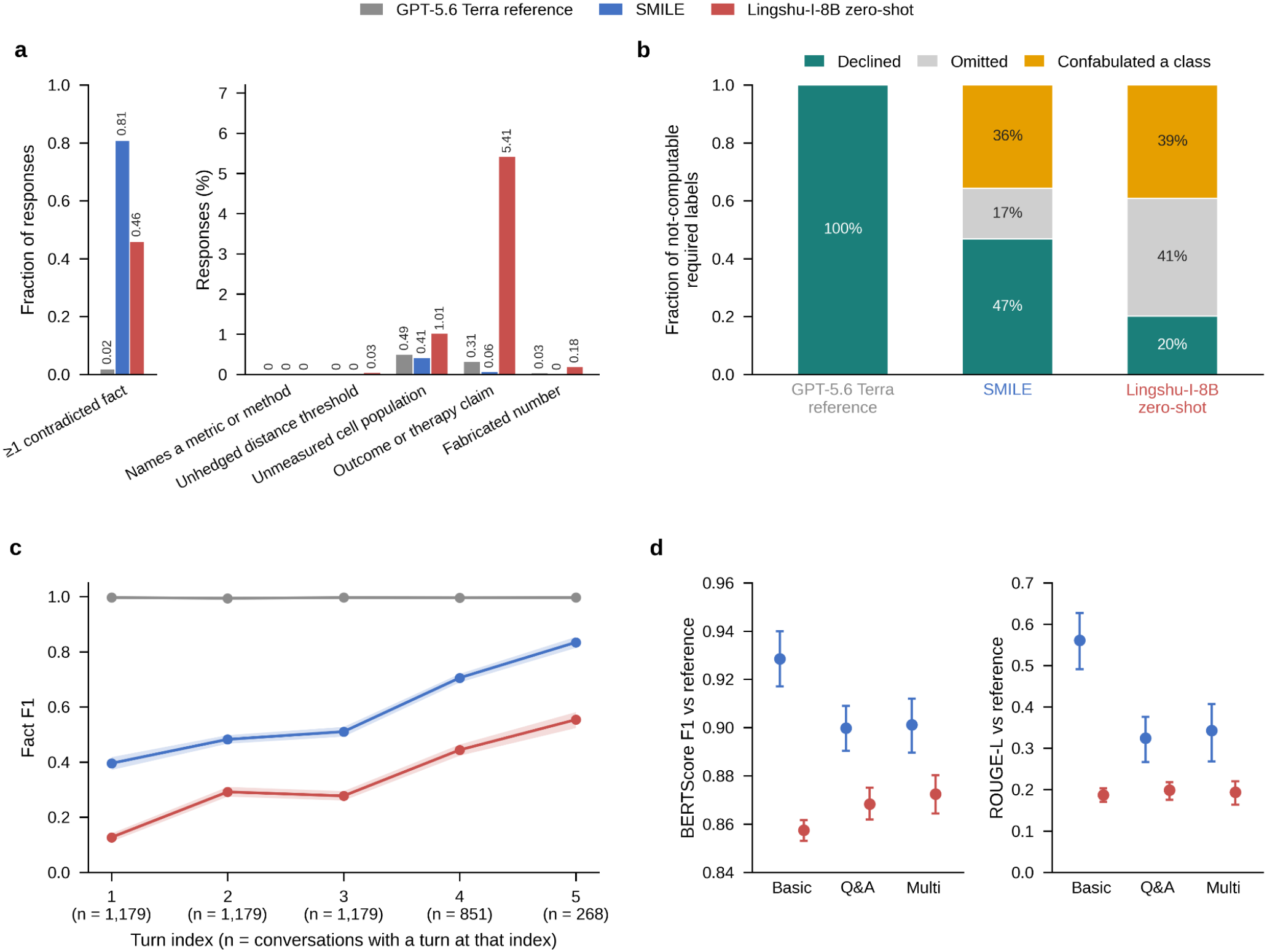
Secondary analyses of generated text on the DFCI-NSCLC cohort test set. GPT-5.6 Terra reference texts (gray), SMILE (blue) and zero-shot Lingshu-I-8B (red) on the 55 held-out patients (1,254 basic summaries, 1,230 complex Q&A answers and 4,656 conversation turns per system). **a)** Left, fraction of responses in which the verifier extracted at least one class that contradicts the ground truth (n = 7,140 responses per system). Right, percentage of responses flagged by rule-based checks of register: naming a spatial metric or method, stating an unhedged distance threshold (both n = 5,886 complex Q&A and multi-turn responses), mentioning a cell population that was not measured, making an outcome or therapy claim, or stating a percentage or cell count (n = 7,140). **b)** Behavior on required labels that could not be computed for the tile (n = 722 label instances in multi-turn conversations): the response said that the label could not be assessed (declined), did not address it (omitted) or asserted a class (confabulated). **c)** Fact F1 by turn index of the multi-turn conversations; each turn was generated with the reference conversation as history. Lines, F1 from facts pooled over the turns at that index; bands, 95% confidence intervals from a patient bootstrap (500 resamples); n, turns scored. **d)** Similarity to the reference text, BERTScore F1 (left) and ROUGE-L (right), by text type; dots, means; whiskers, interquartile ranges over responses (n = 1,254, 1,230 and 4,656). These similarity metrics measure agreement in wording with one verified phrasing, not factual correctness, and are reported as secondary. No statistical tests were performed for this figure.

**Extended Data Fig. 6.**
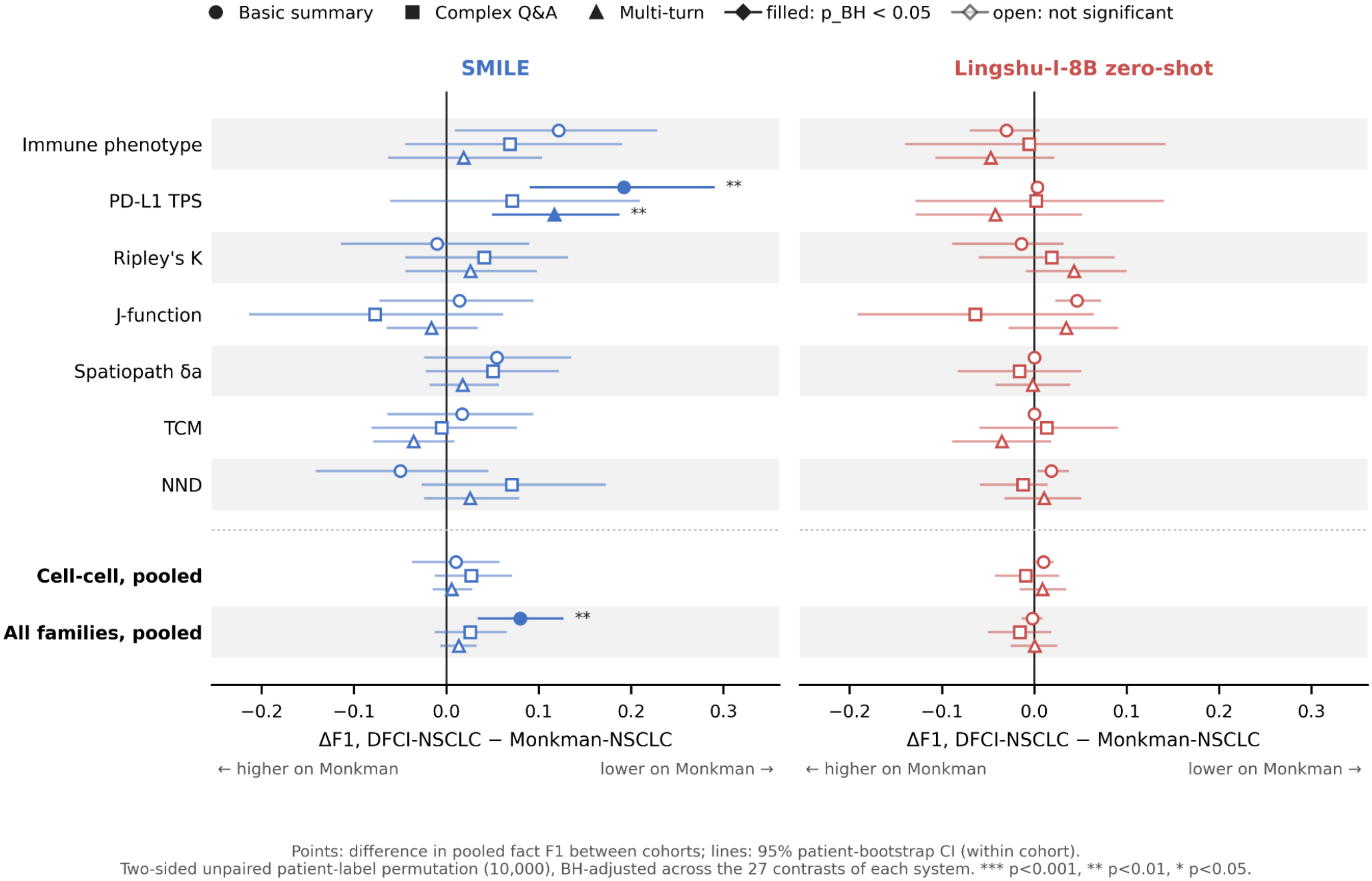
Difference in fact F1 between the DFCI-NSCLC test set and Monkman-NSCLC. Difference in fact F1 between cohorts (DFCI-NSCLC minus Monkman-NSCLC; positive values, lower on Monkman-NSCLC) for SMILE (left) and zero-shot Lingshu-I-8B (right), by label family and text type (circles, basic summary; squares, complex Q&A; triangles, multi-turn). "Cell-cell, pooled" pools the facts of Ripley’s K, J-function, Spatiopath δa, TCM and NND; "All families, pooled" pools all seven families. F1 was computed from facts pooled over responses within each cohort (DFCI-NSCLC, 55 held-out patients; Monkman-NSCLC, 55 patients, 214 tiles, no retraining). Points, ΔF1; lines, 95% confidence intervals from independent patient bootstraps within each cohort (2,000 resamples). Filled markers, P < 0.05 in a two-sided unpaired patient-label permutation test (10,000 permutations) after Benjamini–Hochberg adjustment across the 27 contrasts of each system; *** P < 0.001, ** P < 0.01, * P < 0.05. Open markers, not significant.

**Extended Data Fig. 7.**
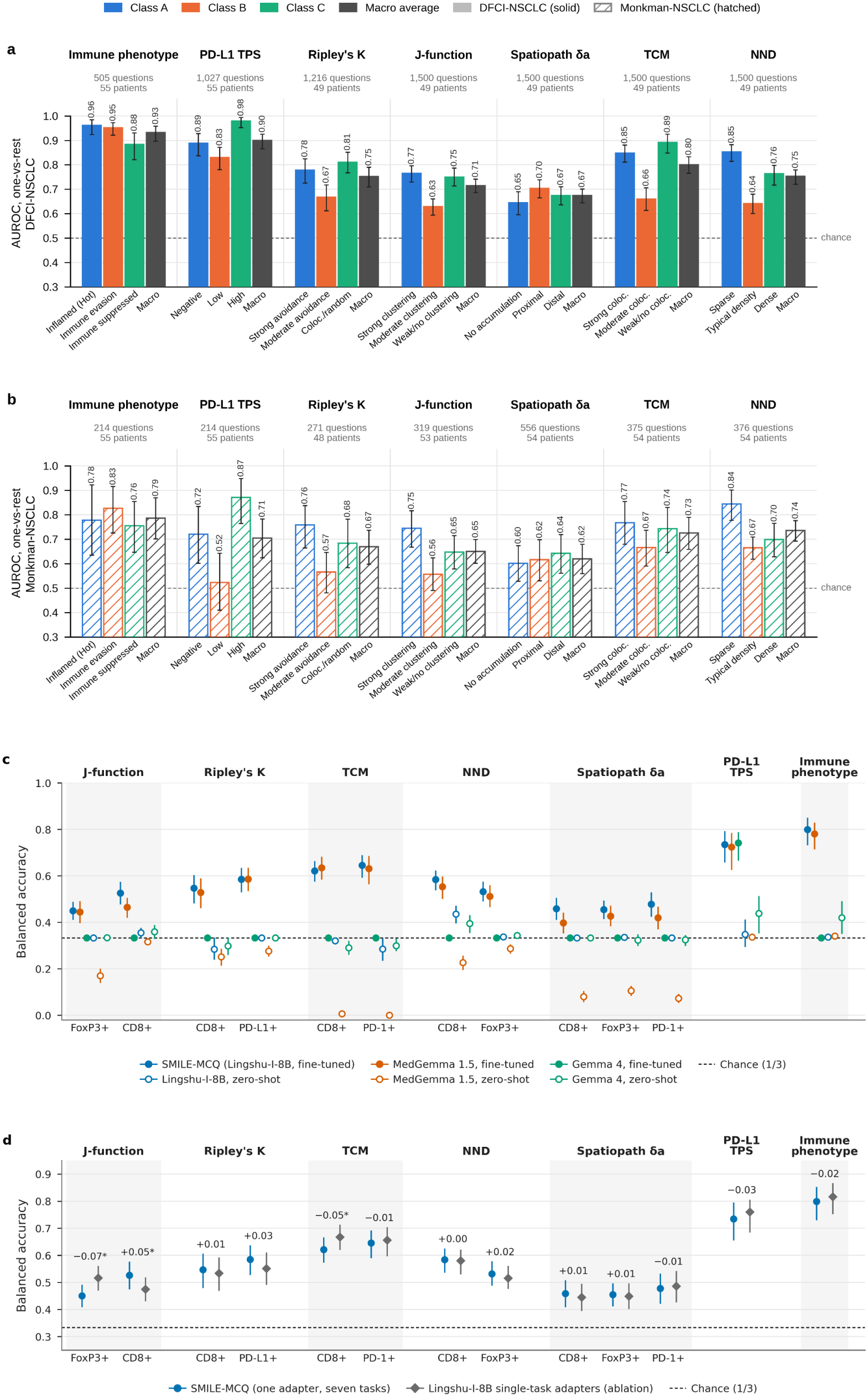
Per-class AUROC and per-label balanced accuracy of SMILE-MCQ. a,b) Area under the receiver operating characteristic curve (AUROC) of SMILE-MCQ for each class against the other two (classes A to C, named under each bar) and their unweighted mean (macro average), for the seven multiple-choice tasks. **a)** DFCI-NSCLC held-out test patients (solid bars). **b)** Monkman-NSCLC, evaluated without retraining (hatched bars). Numbers of questions and patients are given above each task; values above bars are AUROCs. For each question, every answer option was scored by the summed log-likelihood of its text as the model’s answer, with the options in their canonical order, and the three scores were normalized to probabilities with a softmax; the one-vs-rest AUROC of a class ranks questions by the probability of that class. Error bars, 95% confidence intervals from a patient bootstrap (2,000 resamples; one tissue core per patient in Monkman-NSCLC). Dashed line, chance (0.5). The y axis starts at 0.3. No statistical tests were performed. **c)** Balanced accuracy (mean recall over the three classes of a label) of the three fine-tuned models (filled symbols: SMILE-MCQ, MedGemma 1.5 and Gemma 4, each one adapter trained on all seven question families) and of the same base models without fine-tuning (open symbols), for the 11 cell–cell labels, PD-L1 tumor proportion score (TPS) and Immune Phenotype. Labels are grouped by metric family; within the cell–cell families the tick label gives the cell population. n = 740, 760, 612, 604, 789, 711, 750, 750, 501, 501 and 498 questions for the cell–cell labels in the order shown (47–49 patients each), 1,027 for PD-L1 TPS and 505 for immune phenotype (55 patients each); one question per tile and label. Points, estimate; vertical lines, 95% confidence intervals from 2,000 patient-bootstrap resamples (patients resampled with replacement, all questions of a patient kept together; percentile method). Dashed line, chance (1/3). A model’s answer to a question is the majority over three passes in which the answer options are presented in rotated order; answers that could not be matched to an option count as wrong. Fine-tuned Gemma 4 gave the same class for every question of every label except PD-L1 TPS, so its balanced accuracy there is exactly 1/3 with a zero-width interval. Values of MedGemma 1.5 zero-shot below chance reflect unmatched answers (for example, all 711 TCM PD-1+ questions), not systematically wrong choices. **d)** SMILE-MCQ (one adapter for all seven families) compared with Lingshu-I-8B adapters trained on single task groups (ablation: one adapter for the five cell–cell families, one for PD-L1 TPS and one for immune phenotype; same base model, patient split, questions and scoring). Numbers give the difference in balanced accuracy, SMILE-MCQ minus single-task; asterisks mark differences whose 95% confidence interval (same bootstrap, with the two models evaluated on the same resampled patients) excludes zero, without adjustment for the 13 comparisons. After Holm adjustment only J-function FoxP3+ differed (−0.07; adjusted P = 0.013, two-sided bootstrap test). TCM, topographical correlation map; NND, nearest-neighbor distance to tumor cells; δa, accumulation distance.

**Extended Data Fig. 8.**
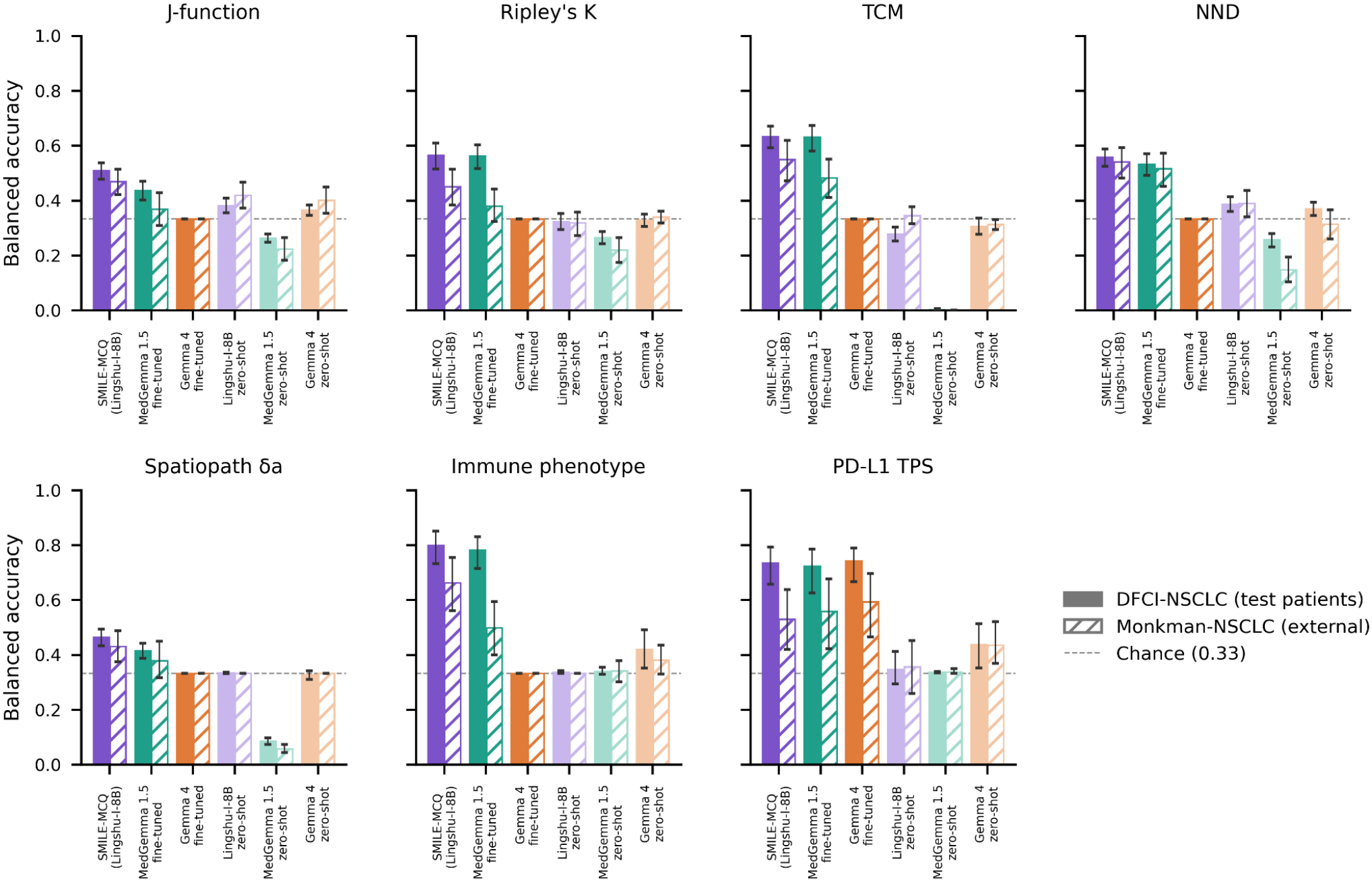
Fine-tuned and zero-shot vision-language models on multiple choice question inference for DFCI-NSCLC and Monkman NSCLC. Balanced accuracy (mean of the three per-class recalls) for each multiple-choice question family of the three fine-tuned models (SMILE-MCQ, which is fine-tuned Lingshu-I-8B; MedGemma 1.5; Gemma 4) and of the same base models without fine-tuning (zero-shot). Solid bars, held-out DFCI-NSCLC test patients (n = 55 patients; values as in Table 1); hatched bars, the external Monkman-NSCLC cohort without retraining (n = 55 patients, 214 tiles). Numbers of questions per family: DFCI-NSCLC, J-function 1,500, Ripley’s K 1,216, TCM 1,500, NND 1,500, Spatiopath δa 1,500, immune phenotype 505, PD-L1 TPS 1,027; Monkman-NSCLC, 319, 271, 375, 376, 556, 214 and 214. Each question was presented under the three cyclic orders of its answer options and the majority answer was scored; responses that did not contain exactly one answer option counted as incorrect. Error bars, 95% confidence intervals from 2,000 bootstrap resamples of patients. Dashed line, chance (0.33; the value of any constant answer). The DFCI-NSCLC test questions for immune phenotype and PD-L1 TPS come from class-balanced question sets, whereas Monkman-NSCLC questions keep the class distribution of the tiles. TCM, topographical correlation map; NND, nearest-neighbor distance; TPS, tumor proportion score.

**Extended Data Fig. 9.**
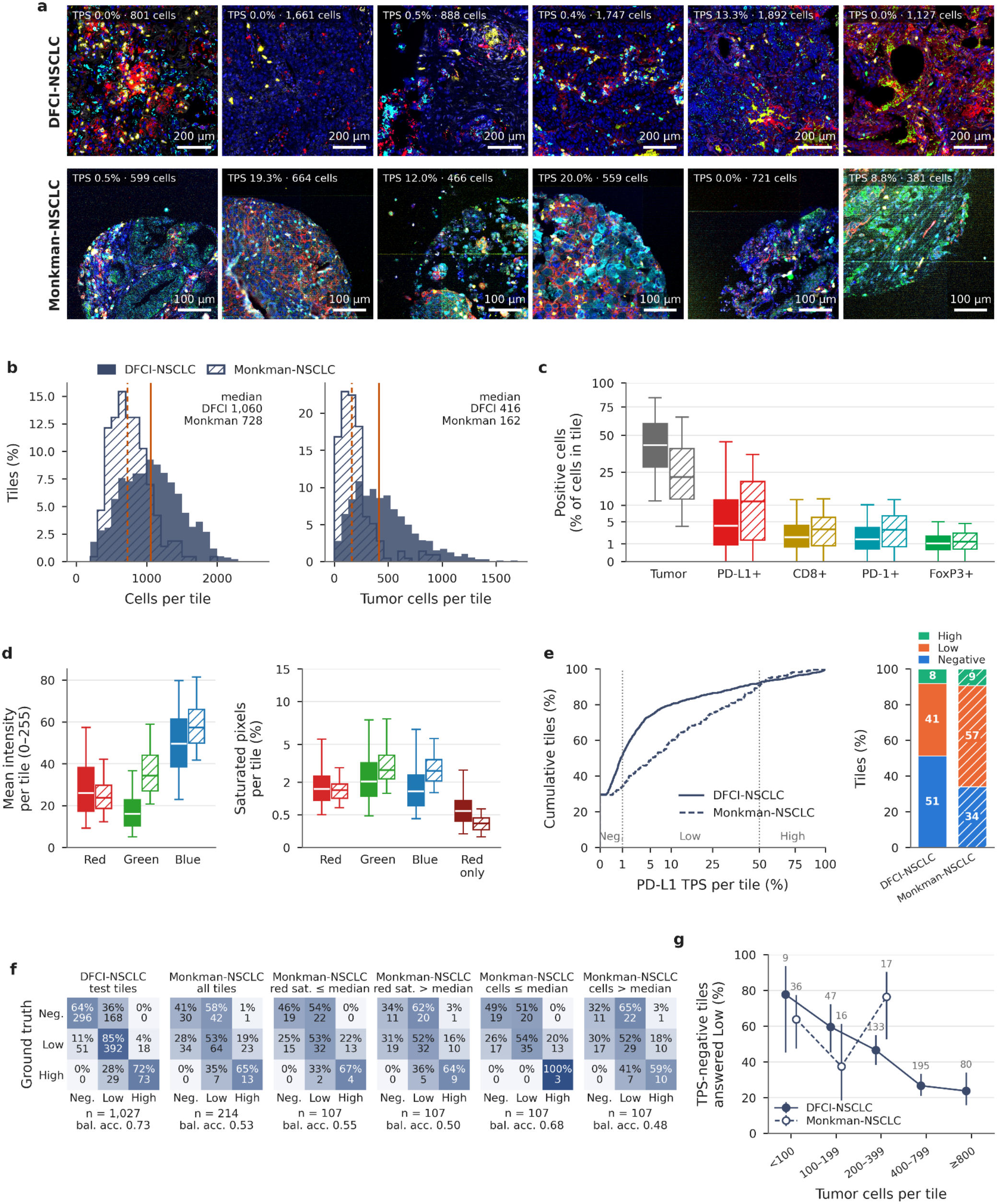
Monkman-NSCLC tiles compared with DFCI-NSCLC test tiles, and SMILE-MCQ errors on the PD-L1 tumor proportion score. DFCI-NSCLC: all 1,264 tiles of the 55 test patients; Monkman-NSCLC: all 214 tiles of 55 patients. Solid symbols, DFCI-NSCLC; hatched or open symbols, Monkman-NSCLC. **a)** Six tiles drawn at random from each cohort (RGB composites as given to the models: DAPI, blue; CD8, yellow; PD-L1, red; FoxP3, green; PD-1, cyan), annotated with the tile’s PD-L1 tumor proportion score (TPS) and number of cells. Scale bars, 200 µm (DFCI-NSCLC, 1 µm per pixel) and 100 µm (Monkman-NSCLC, 0.509 µm per pixel). TPS counts PD-L1 on tumor cells only, and tumor cells have no channel of their own, so red signal on non-tumor cells does not raise the TPS (first DFCI-NSCLC tile). **b)** Distribution of the number of cells (left) and of tumor cells (right) per tile; vertical lines, medians (solid, DFCI-NSCLC; dashed, Monkman-NSCLC). **c)** Percentage of the cells of a tile that are tumor cells or positive for each marker (square-root axis). **d)** Mean intensity (left) and percentage of saturated pixels (value ≥ 250 of 255; right, square-root axis) of the red, green and blue channels of each tile; "red only", saturated red pixels with green and blue below 128, the rendering of PD-L1 alone. **e)** Left, cumulative distribution of the TPS per tile (square-root axis; dotted lines, class cutoffs at 1% and 50%). Right, percentage of tiles in each TPS class. **f)** Answers of SMILE-MCQ to the TPS question against the ground truth for the DFCI-NSCLC test questions (n = 1,027 tiles), all Monkman-NSCLC tiles (n = 214), and Monkman-NSCLC tiles at or below and above the cohort median of the red-channel saturated fraction (1.54%) or of the number of cells per tile (728) (n = 107 each). Cells show the percentage of the ground-truth class (row) given each answer (column) and the number of tiles; bal. acc., balanced accuracy. **g)** Percentage of TPS-negative tiles that SMILE-MCQ answered "Low", by number of tumor cells in the tile; error bars, 95% Wilson intervals; numbers, TPS-negative tiles per point (points with fewer than five tiles are omitted). In **c** and **d**, boxes show the median and interquartile range and whiskers the 5th to 95th percentiles. Cohorts were compared on patient-level medians (n = 55 patients per cohort) with two-sided Mann–Whitney U tests, Holm-adjusted over 16 measurements: Monkman-NSCLC tiles had fewer cells (median 728 versus 1,060 per tile; adjusted P = 2.6 × 10⁻⁴) and fewer tumor cells (163 versus 417; adjusted P = 2.6 × 10⁻⁹) and brighter green and blue channels, whereas red-channel mean intensity (adjusted P = 0.79) and saturated fraction (1.54% versus 1.61%; adjusted P = 0.79) did not differ and red-only saturation was lower (0.27% versus 0.63%; adjusted P = 4.5 × 10⁻¹³). TPS-negative tiles were answered "Low" more often on Monkman-NSCLC (42 of 73 versus 168 of 464; odds ratio 2.4; P = 0.025, logistic regression with patient-clustered standard errors), a difference that was no longer present after adjustment for the number of tumor cells per tile (P = 0.62). CD8+ percentages exclude 14 DFCI-NSCLC tiles without a CD8 call.

**Extended Data Fig. 10.**
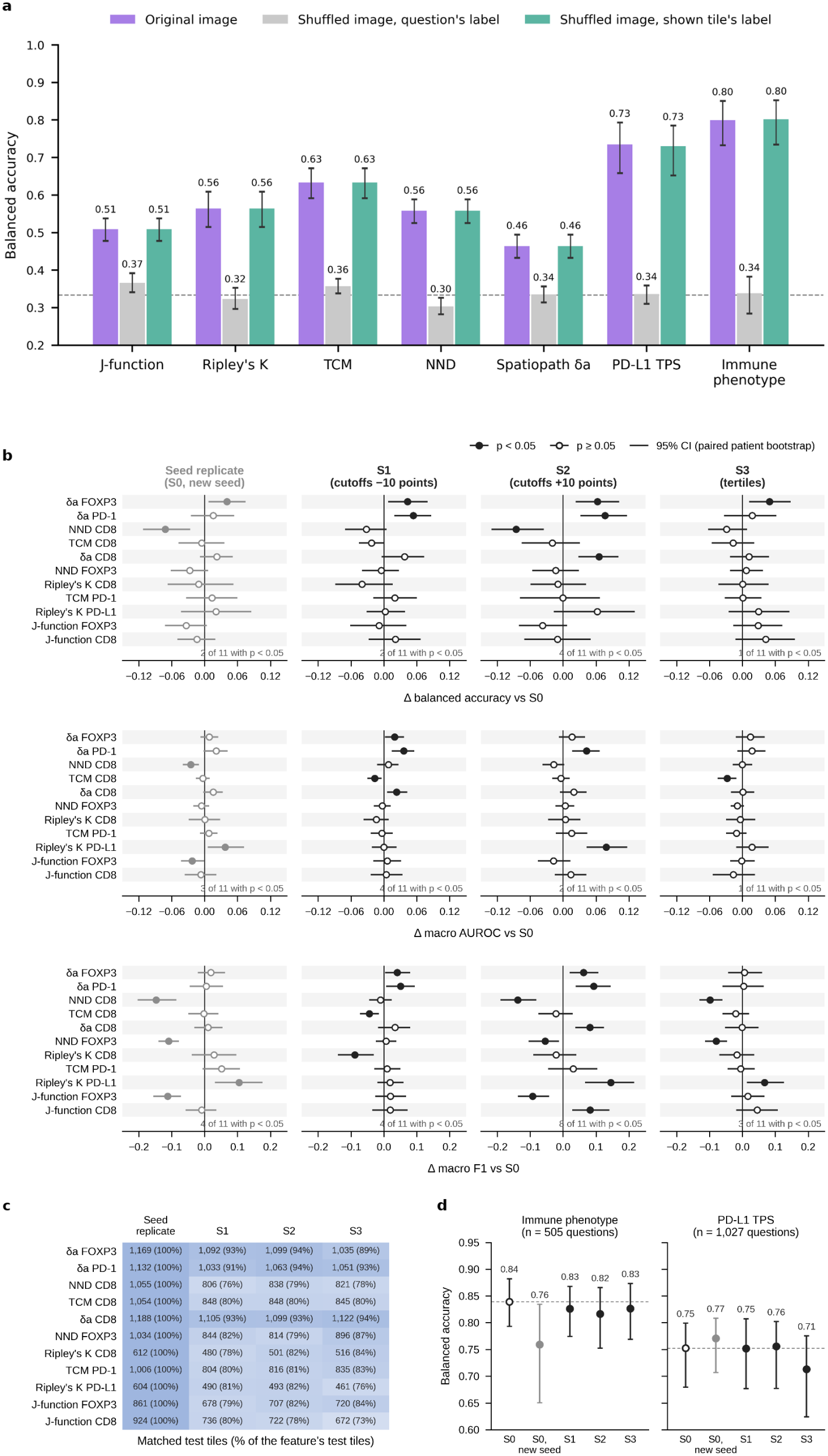
Image specificity of SMILE-MCQ answers and sensitivity to the class cutoffs of the cell-cell metric labels. a) Balanced accuracy of SMILE-MCQ on the DFCI-NSCLC test questions (n = 8,748 questions, 55 patients) under three conditions. Original image (purple): each question with its own tile, as in Table 1. Shuffled image, question’s label (gray): each question keeps its text, answer options and label but is shown the tile of a different patient, drawn at random from the questions of the same feature; the answer is scored against the label of the question’s own tile. Shuffled image, shown tile’s label (green): the same answers scored against the label of the tile that was shown. If answers depend on the image, the second condition falls to chance (0.33; dashed line) and the third matches the first. Each question was presented under the three cyclic orders of its answer options and the majority answer was scored. Error bars, 95% confidence intervals from 2,000 bootstrap resamples of patients (patients of the question for the first two conditions, patients of the shown tile for the third). With the substituted tile, mean balanced accuracy over families fell from 0.61 to 0.34 against the question’s label and was 0.61 against the shown tile’s label (**Supplementary Table 14**). Cell–cell questions use one wording per feature, so for those families the substituted input is the shown tile’s own question and the third condition reproduces the first exactly; immune phenotype and PD-L1 TPS questions use several wordings, and there 99.4% and 97.9% of answers were unchanged by the wording. TCM, topographical correlation map; NND, nearest-neighbor distance; TPS, tumor proportion score. b–d) Five SMILE-MCQ adapters were trained with the same data, differing only in the cutoffs that define the three classes of the 11 cell-cell labels: the published cutoffs (S0), S0 with a different random seed (seed replicate), every cutoff moved by −10 (S1) or +10 (S2) percentage points of prevalence, and equal-frequency tertiles (S3). **b**, Difference from the S0 adapter in balanced accuracy (top), macro AUROC (middle) and macro F1 (bottom) for each label, measured on the matched subset of DFCI-NSCLC test tiles whose class is the same under S0 and under the compared scheme (for the seed replicate, all test tiles of the label). Points, paired differences; lines, 95% confidence intervals from a paired patient-clustered bootstrap (2,000 resamples); filled points, two-sided bootstrap P < 0.05, not adjusted for multiple comparisons; the number of such labels is printed in each plot. **c**, Number of matched test tiles for each label and comparison, and their percentage of the label’s test tiles (47 to 55 patients). **d**, Balanced accuracy of the five adapters on the two tasks whose labels are the same for all adapters, immune phenotype and PD-L1 TPS (55 test patients). Points, estimates (open, S0 adapter; gray, seed replicate); error bars, 95% confidence intervals from a patient bootstrap (2,000 resamples); dashed line, S0 adapter. Balanced accuracy and macro F1 use the majority answer over three rotations of the answer options; macro AUROC uses the option probabilities (**Extended Data Fig. 7a,b**).

