## Supplementary Information for "Spatial Multiplex Immunofluorescence Language Engine (SMILE) facilitates conversation-based proteomics imaging analysis"

Supplementary Discussion | Prospects for an end-to-end agentic workflow	3

Supplementary Figure 1 | Training and validation loss of SMILE and the multiple-choice models on multiple choice question inference.	4

Supplementary Table 1 | Cohort and data-partition statistics for DFCI-NSCLC and Monkman-NSCLC	5

Supplementary Table 2 | Definitions, class cutoffs and question wording of the 13 spatial labels	5

Supplementary Table 2b | Alternative class cutoffs used in the cutoff-sensitivity analysis	6

Supplementary Table 3 | Class distribution of the 13 labels by data partition and cohort	6

Supplementary Table 4 | Size of the GPT-5.6 Terra text corpus and audits of the automated verifier	7

Supplementary Table 5 | Model and training configuration of SMILE, SMILE-MCQ, and the comparison vision-language models.	8

Supplementary Table 6 | Fact-level precision, recall and F1 of SMILE and zero-shot Lingshu-I-8B on DFCI-NSCLC, by metric family and conversation type.	8

Supplementary Table 6b | Differences in SMILE fact-level F1 between conversation types on DFCI-NSCLC.	9

Supplementary Table 7 | Fact-level F1 of SMILE and zero-shot Lingshu-I-8B on DFCI-NSCLC and Monkman-NSCLC, by metric family and conversation type.	9

Supplementary Table 7b | Fact-level precision, recall and F1 of SMILE and zero-shot Lingshu-I-8B on Monkman-NSCLC, by metric family and conversation type.	10

Supplementary Table 8 | Fact-level precision, recall and F1 for each of the 13 labels: SMILE, zero-shot Lingshu-I-8B and the GPT-5.6 Terra reference texts.	10

Supplementary Table 9a | Per-class precision, recall and F1 of SMILE-MCQ on DFCI-NSCLC and Monkman-NSCLC.	10

Supplementary Table 9b | Balanced accuracy of SMILE-MCQ compared with chance on DFCI-NSCLC and Monkman-NSCLC.	11

Supplementary Table 9c | Difference in SMILE-MCQ balanced accuracy between DFCI-NSCLC and Monkman-NSCLC, by metric family.	11

Supplementary Table 10 | Multiple-choice performance of all vision-language models for each of the 13 labels on DFCI-NSCLC.	12

Supplementary Table 10b | Per-class one-vs-rest AUROC of SMILE-MCQ on DFCI-NSCLC.	12

Supplementary Table 10c | Performance of SMILE-MCQ for each of the 13 labels on Monkman-NSCLC.	12

Supplementary Table 11 | Balanced accuracy of fine-tuned and zero-shot vision-language models on the external Monkman-NSCLC cohort.	13

Supplementary Table 12 | Vision-only models, the abundance baseline and SMILE-MCQ on identical test questions, by metric family.	13

Supplementary Table 12b | Vision-only models, the abundance baseline and SMILE-MCQ on identical test questions, for each of the 13 labels.	13

Supplementary Table 12c | Configuration and model selection of the vision-only models and the abundance baseline.	14

Supplementary Table 12d | Difference in balanced accuracy between SMILE-MCQ and each vision-only model on identical test questions.	14

Supplementary Table 13 | Sensitivity of multiple-choice performance to the class cutoffs: paired comparisons with the reference model.	14

Supplementary Table 13b | Range of multiple-choice performance across cutoff schemes, seed-replicate difference and numbers of matched tiles.	15

Supplementary Table 13c | Balanced accuracy of the five cutoff-sensitivity models on each task, including the tasks whose labels were not altered.	15

Supplementary Table 13d | Error rate of the reference multiple-choice model by distance of the tile from the nearest class cutoff.	16

Supplementary Table 14 | Shuffled-image control for SMILE-MCQ on the DFCI-NSCLC test questions.	16

Supplementary Table 15 | Required facts in the SMILE training text compared with the prevalence of each class, by label and conversation type.	16

Supplementary Table 15b | Size and composition of the required sets of the SMILE training text by conversation type.	17

Supplementary Table 16 | Reference-free scoring of free-text responses: correctness of the facts SMILE and zero-shot Lingshu-I-8B state, by cohort, metric family and conversation type.	17

Supplementary Table 16b | Correctness of SMILE and zero-shot Lingshu-I-8B on the facts both models stated in the same response.	17

Supplementary Table 16c | How much SMILE, zero-shot Lingshu-I-8B and the reference texts say about the 13 spatial metrics, and why required facts are missed.	18

Supplementary Note 1 | Description of system prompts and question templates for text generation	18

###### Supplementary Discussion | Prospects for an end-to-end agentic workflow

A natural next step for SMILE is an end-to-end agentic workflow in which a user uploads an mIF image, AI agents segment and phenotype the cells and calculate spatial metrics, and an LLM trained to interpret those metrics reports the results to the user. Such a framework would remove the need for paired image-text training and would let users inspect the spatial metric values calculated for each image, rather than relying on a model’s description alone. However, this framework is not yet feasible because current mIF pre-processing tools cannot run reliably without human quality control. Every spatial metric is calculated from cell coordinates and phenotypes, which depend on cell segmentation, marker-positivity thresholding, and cell type assignment, and in our cohorts each of these steps required manual intervention. When processing the Monkman-NSCLC cohort, Cellpose required manual parameter tuning to segment the images accurately, marker-positivity thresholds and the image contrast on which they were applied had to be adjusted, and the resulting cell compositions had to be checked against biologically expected proportions before spatial metrics could be reliably calculated (see Methods of the main text). Errors at any of these steps carry directly into the spatial metrics, so an unsupervised agent could report incorrect values with no indications that they are wrong, and the LLM interpreting them would have no way to detect the error. SMILE avoids this problem at inference because curated pre-processing is needed only to create its training data; the model reads spatial organization directly from the image. As segmentation and phenotyping tools become accurate enough to run without manual verification, a fully agentic version of SMILE will become possible.

###### Supplementary Figure 1 | Training and validation loss of SMILE and the multiple-choice models on multiple choice question inference.

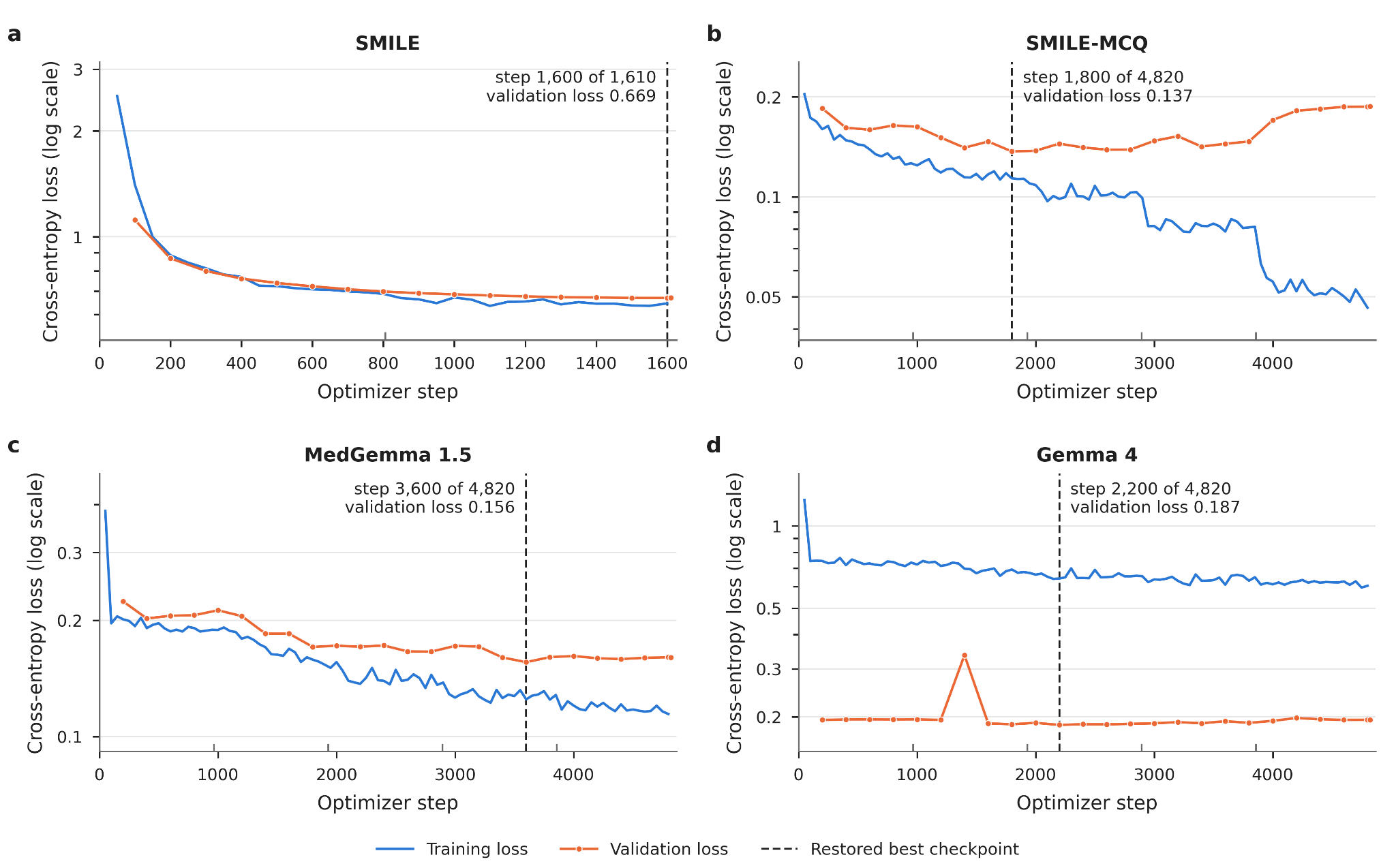

Token-level cross-entropy loss against the optimizer step (one step = 32 training examples) for **a**, SMILE (Lingshu-I-8B fine-tuned on the conversation corpus; two epochs, 1,610 steps), **b**, SMILE-MCQ (Lingshu-I-8B), **c**, MedGemma 1.5 and **d**, Gemma 4, each fine-tuned on the seven multiple-choice question families (five epochs, 4,820 steps). Blue lines, training loss averaged over the preceding 50 steps. Orange points, loss on a fixed set of examples from the validation patients (600 examples in **a**; 100 per question family, 700 in total, in **b**–**d**), evaluated every 100 steps (**a**) or 200 steps (**b**–**d**) and at the last step. Dashed vertical lines, the checkpoint with the lowest validation loss, which was restored and used for every evaluation in this study: step 1,600 (validation loss 0.669) for SMILE, 1,800 (0.137) for SMILE-MCQ, 3,600 (0.156) for MedGemma 1.5 and 2,200 (0.187) for Gemma 4. Short ticks on the x axis mark epoch boundaries. Loss axes are logarithmic and differ between panels. In **b**, validation loss rises after about step 3,800 while training loss keeps falling (overfitting), which the checkpoint selection avoids. In **d**, validation loss stays between 0.187 and 0.196 apart from one excursion (0.336 at step 1,400), consistent with the single-class answers of this model on six of the seven families (**Extended Data Fig. 7c,d**).

###### Supplementary Table 1 | Cohort and data-partition statistics for DFCI-NSCLC and Monkman-NSCLC

**a)** Numbers of patients, samples, regions of interest (ROIs), tiles and cells in the whole DFCI-NSCLC cohort, in its training, validation and test sets (382, 109 and 55 patients; the three sets partition the cohort, so their counts add up to the whole-cohort row) and in the external Monkman-NSCLC cohort. Samples are whole-slide images in DFCI-NSCLC and tissue microarray cores in Monkman-NSCLC, which has one core per patient, so that its Samples and ROIs columns both count cores. Candidate tiles: tiles of 896 × 896 pixels laid on each ROI or core, with up to 50% overlap at the edges, before quality control (1 pixel = 1 µm in DFCI-NSCLC and 0.509 µm in Monkman-NSCLC). Failed tile QC: tiles removed because tissue covered less than 10% of the tile, the tile held fewer than 200 cells or more than 20% of the tile was padding. Tiles (QC passed): tiles used in every analysis. Unique cells: segmented cells counted once, after removal of the duplicates created by tile overlap. Tile-table rows: the number of rows summed over the per-tile cell tables, which counts cells in overlapping tile borders more than once and gives one row per positive marker to non-tumor cells positive for more than one of PD-1, PD-L1, FoxP3 and CD8. Unique cells per tile: mean and median number of cells per tile. **b)** Exclusive phenotype of every unique cell, n (% of unique cells). A tumor cell is labeled Tumor whatever its PD-L1 status. A non-tumor cell positive for several markers is assigned to the first positive marker in the order PD-1, PD-L1, FoxP3, CD8, so the CD8+ and FoxP3+ columns exclude cells that are also PD-1+ or PD-L1+. Other: non-tumor cells negative for all four markers. Unlabeled: cells without a marker call (DFCI-NSCLC only). **c)** Marker positivity counted separately for each marker, n (% of unique cells); a cell can be counted in several columns. PD-L1+ tumor cells are the numerator of the PD-L1 tumor proportion score. The 55 DFCI-NSCLC test patients and the 55 Monkman-NSCLC patients are different patients.

File Name: tableS01_cohort_split_statistics.csv

###### Supplementary Table 2 | Definitions, class cutoffs and question wording of the 13 spatial labels

One row per label. Each label is a three-class property of a single 896 × 896 pixel tile. Scale: level of analysis (Cell-cell, pairwise spatial statistics between cell populations; Neighborhood, cluster of local cellular composition; Biomarker, a clinical score of the tile, referred to as the tissue scale in the main text). Metric family: the seven families used throughout the manuscript. Cell populations: the populations that enter the statistic; for Ripley's K, the topographical correlation map (TCM) and Spatiopath δa the pair is ordered as listed. Radius or parameter: the analysis radius, or the histogram bin at which the cumulative distribution function (CDF) is read. Radii were applied in pixels and are given in µm for DFCI-NSCLC, where 1 pixel = 1 µm. Quantity that is binned: the continuous value to which the two cutoffs are applied. Class 1 to Class 3 (range): the answer text shown to the models, followed by the range of values of the class. For the cell-cell labels other than Spatiopath δa, a value equal to a cutoff belongs to the class above it; for Spatiopath δa, δa = 0 is class 1 and δa = 50 µm belongs to class 2. Immune phenotype has no numeric range: each tile is assigned to one of four clusters of neighborhood composition, the clusters are matched to four published phenotype signatures using the listed features (proportions of marker-positive cells and ratios of these proportions), and the immune desert and regulatory T cell-dominated phenotypes are merged into Immune Suppressed (Cold/Treg) (Methods). Excluded tiles: tiles that receive no label for that feature. Basis for the cutoffs: the rationale for the cutoff values. Question stem: the question asked of the multiple-choice models, without the marker color key and the answer options. For the nearest-neighbor distance (NND) labels the question and the answer options speak of how densely the marker-positive cells are packed, whereas the measured quantity is the distance from each marker-positive cell to its nearest tumor cell (Sparse, far from tumor; Dense, close to tumor). CSR, complete spatial randomness; TPS, tumor proportion score. The alternative cutoffs of the sensitivity analysis are given in Supplementary Table 2b.

File Name: tableS02_metric_definitions_cutoffs.csv

###### Supplementary Table 2b | Alternative class cutoffs used in the cutoff-sensitivity analysis

One row per cell-cell label; the immune phenotype and PD-L1 TPS labels were not altered and are not listed. Cutoff scale: the scale on which the cutoffs apply (J(r); log(K / πr²); CDF fraction; δa in µm). n training tiles: tiles of the 382 training patients with a defined label, on which all data-driven cutoffs were fitted. For each scheme the lower and upper cutoff are given, followed by the resulting class prevalence among the training tiles (class 1 / class 2 / class 3, in the class order of Supplementary Table 2). S0: the reference cutoffs of Supplementary Table 2. S1: every class boundary moved 10 percentage points of training prevalence downward (the quantile of each S0 cutoff in the training distribution minus 0.10). S2: every boundary moved 10 percentage points upward. S3: equal-frequency tertiles of the training distribution, which carry no biological meaning. For Spatiopath δa the lower boundary (δa = 0, no significant accumulation) is fixed by a significance test and was not moved; the quantiles of the upper boundary were taken among non-zero values. Target quantiles were kept between 0.05 and 0.95, with at least 0.05 between the two boundaries. For NND CD8+ under S1 the lower cutoff was placed just above a group of tied zero values (0.045), which gives a class 1 prevalence of 7% instead of 6%. The wording of the answer options was the same under every scheme.

File Name: tableS02b_alternative_cutoffs.csv

###### Supplementary Table 3 | Class distribution of the 13 labels by data partition and cohort

Entries are n (% of the label's tiles or questions in that column). The All classes row gives the number of tiles (one question per tile and label) and the number of patients who contribute. Classes are listed in the order of Supplementary Table 2. DFCI train, validation and test, all labelable tiles: every quality-controlled tile of the 382, 109 and 55 patients that has a defined label, without class balancing; these columns show the natural class distribution of the cohort. A label is undefined when the metric cannot be computed for the tile, when J = 0 or K = 0, or, for PD-L1 TPS, when the tile has no tumor cells. SMILE-MCQ training records: the questions on which the three multiple-choice models were trained (30,838 in total). For each cell-cell label the classes were balanced by undersampling to the size of the smallest class, and each family was then limited to 4,000 questions sampled evenly over its labels and classes (666 or 667 questions per class and label in the families with two labels, 444 or 445 in Spatiopath δa). Immune phenotype and PD-L1 TPS questions had been balanced by undersampling before the patients were partitioned (immune phenotype to equal class sizes, PD-L1 TPS to at most two to one between the largest and the smallest class) and were not limited further, which is why their counts are below those of the all-labelable-tile columns. SMILE-MCQ validation records: questions from the validation patients, from which the 100 questions per task used to monitor the validation loss during training were drawn; their number was not limited, and the classes of a label differ in size by at most three to one. DFCI test question set: the questions on which every model was scored, from the test patients, limited to 1,500 per cell-cell family by the same even sampling over labels and classes, which moves the class distribution toward balance wherever the limit applies (Ripley's K has 1,216 test questions and was not limited). Monkman-NSCLC question set: every tile with a defined label among the 214 quality-controlled tiles, without balancing or limit. The J-function, Ripley's K, TCM and NND were computed for 11,767 of the 12,599 DFCI-NSCLC tiles (511 of the 546 patients: 361 training, 101 validation and 49 test patients); Spatiopath δa, immune phenotype and PD-L1 TPS were computed for all tiles, but the Spatiopath δa questions were drawn from the same 511 patients. The cell-cell training questions therefore come from 336 to 359 of the 382 training patients and the cell-cell test questions from 47 to 49 of the 55 test patients, depending on the label, whereas the immune phenotype and PD-L1 TPS test questions cover all 55 test patients. Before merging, the Immune Suppressed (Cold/Treg) class comprised 4,102 immune desert and 4,637 regulatory T cell-dominated tiles in DFCI-NSCLC.

File Name: tableS03_class_distribution.csv

###### Supplementary Table 4 | Size of the GPT-5.6 Terra text corpus and audits of the automated verifier

**a)** Training text generated for DFCI-NSCLC tiles. One text per tile and conversation type was written by GPT-5.6 Terra from the tile's fact sentences and kept only if the verifier accepted it within three attempts. The verifier is a second GPT-5.6 Terra call that extracts the classes stated in the text and compares them with the tile's measured classes (recall on the required facts and precision on all 13 labels), together with structural checks for Complex Q&A and Multi-turn. Tiles attempted: all 12,599 quality-controlled tiles for Basic summary; Complex Q&A and Multi-turn were attempted only for the 12,483 tiles with an accepted Basic summary. First-attempt acceptance is given as a percentage of the tiles attempted and as a percentage of the accepted texts. Records, train, validation and test: accepted texts of the 382, 109 and 55 patients; SMILE was trained on the three training sets together (25,759 texts). Turns: question-answer exchanges; Basic summary and Complex Q&A have one. Words: whitespace-delimited words of the final texts; a model answer is one answer turn, and answer words per text sums the answer turns of a text. For Multi-turn only: texts that were assigned a question on a feature that could not be evaluated for the tile, and answer turns in which the generator declined part of the question. **b)** Audits of the verifier. Each audit regenerated texts with the production prompts after a deliberate corruption and scored the unmodified verifier; a trial is a single generation attempt on a randomly drawn tile. Recall audit: the class of one required fact was changed before generation and the text was verified against the original facts, so that an accepted text is a false accept. Contradiction audit: a fact outside the required set was changed and added to the required set so that the text states a false claim; detection is reported among the trials in which the false claim was actually written (not recorded per trial for Multi-turn, in which every trial was rejected). Padding audit: the target length was raised (Basic summary to 200 words; Multi-turn to five to eight sentences per answer) with the facts unchanged, and texts rejected by the verifier were counted; for Complex Q&A and Multi-turn this count includes ordinary structural and verification failures and is to be read against the first-attempt rejection rate of the production run (24.2% and 30.7% of the tiles attempted). Decline audit (Multi-turn): tiles with a feature that could not be evaluated were made to receive a question about that feature; a proper decline is a first-attempt text in which a turn names the feature and declines to characterize it. Acceptance criteria were fixed before the audits: false accepts in at most 2% of trials overall and in fewer than 5% in every metric family for the recall and contradiction audits, and proper declines in at least 90% of trials. **c)** Reference texts generated for the Monkman-NSCLC tiles with the same prompts and verifier. These texts serve only as references for scoring; no model was trained on them. Complex Q&A and Multi-turn were attempted for the 212 tiles with an accepted Basic summary. n/a, not applicable.

File Name: tableS04_text_corpus_verifier.csv

###### Supplementary Table 5 | Model and training configuration of SMILE, SMILE-MCQ, and the comparison vision-language models.

**a)** One column per fine-tuned vision-language model. SMILE: the conversational model, one low-rank adaptation (LoRA) adapter on Lingshu-I-8B trained on the three conversation types together (Basic summary, Complex Q&A and Multi-turn). SMILE-MCQ (Lingshu-I-8B), MedGemma 1.5 4B MCQ and Gemma 4 E4B MCQ: one adapter per base model, trained with an identical recipe on the same multiple-choice questions of all seven metric families. Base model parameters: all components of the base model, including the vision encoder; the weights of Gemma 4 E4B hold 8.0 billion parameters although the model is designated as having 4 billion effective parameters. Trained parameters: parameters stored in the adapter, divided into LoRA matrices and modules trained in full (token embeddings and language-model head, where trainable). Quantization: the frozen base weights were loaded in 4-bit precision (NF4 with double quantization, bfloat16 computation), that is, quantized LoRA (QLoRA). LoRA target modules: every linear layer of the language model, the vision encoder and the projector. Evaluation cadence: the validation loss was computed on a fixed random subset of the validation-patient records, and the checkpoint with the lowest validation loss was used as the final adapter. Image tokens per tile: number of image tokens for one 896 × 896 pixel tile; Lingshu-I-8B divides the image into at most six sub-images plus a thumbnail. Answer-option order: for the multiple-choice models the order of the three answer options was permuted during training so that each class appears equally often in each position, and the training target was the text of the correct option. Training records: SMILE, 8,774 Basic summary, 8,580 Complex Q&A and 8,405 Multi-turn texts; multiple-choice models, 4,010 immune phenotype, 6,828 PD-L1 TPS and 5 × 4,000 cell-cell questions (Supplementary Table 3). Wall time: from the start of training to the time the final adapter was written, on a single GPU, including the periodic evaluations. **b)** The configuration of the three vision-only models (DINOv2, H-Optimus-1 and the image encoder of CONCH, adapted with LoRA) and of the abundance baseline is given in Supplementary Table 12c.

File Name: tableS05_model_training_configuration.csv

###### Supplementary Table 6 | Fact-level precision, recall and F1 of SMILE and zero-shot Lingshu-I-8B on DFCI-NSCLC, by metric family and conversation type.

DFCI-NSCLC test set (55 patients; tiles with an accepted reference text of the conversation type). Each generated response was converted by GPT-5.6 Terra into class statements about the 13 labels, which were compared with the measured classes of the tile. Required facts: the facts each response is scored against, namely those stated by the reference text for that tile and prompt, summed over responses; a fact whose metric could not be evaluated for the tile is not counted. Asserted: class statements made by the model for the family. Precision = correct statements / asserted statements; recall = required facts stated without contradiction / required facts; F1 = harmonic mean of the two. All three are computed from counts pooled over the scored responses (one response per tile for Basic summary and Complex Q&A, one per answer turn for Multi-turn), not averaged over tiles. All seven families pooled: counts summed over the families. Both models were scored on identical tiles and prompts; zero-shot is Lingshu-I-8B without adaptation. 95% CI: percentile interval of a bootstrap of patients (2,000 resamples with replacement, F1 recomputed from the resampled pooled counts; the two models resampled together for ΔF1). ΔF1 = F1(SMILE) − F1(zero-shot). P: two-sided paired permutation test at the patient level (10,000 permutations, each exchanging the pooled counts of the two models within a random subset of patients; the smallest attainable P is 1 × 10⁻⁴). Adjusted P: Benjamini-Hochberg adjustment across the 24 rows of the table.

File Name: tableS06_fact_f1_dfci.csv

###### Supplementary Table 6b | Differences in SMILE fact-level F1 between conversation types on DFCI-NSCLC.

Fact-level F1 of SMILE on the DFCI-NSCLC test set (55 patients), compared between conversation types within each metric family; F1 as defined in Supplementary Table 6. ΔF1 = F1(first-named type) − F1(second-named type). 95% CI: paired bootstrap of patients (2,000 resamples, both types resampled together). P: two-sided paired permutation test at the patient level (10,000 permutations, each exchanging the pooled counts of the two conversation types within a random subset of patients; smallest attainable P, 1 × 10⁻⁴). Adjusted P: Benjamini-Hochberg adjustment across the 24 comparisons of the table, of which 21 have an adjusted P below 0.05.

File Name: S06b_conversation_type_contrasts.csv

###### Supplementary Table 7 | Fact-level F1 of SMILE and zero-shot Lingshu-I-8B on DFCI-NSCLC and Monkman-NSCLC, by metric family and conversation type.

F1 is the fact-level F1 defined in **Supplementary Table 6**, computed from facts pooled over the responses of a cohort. DFCI-NSCLC: test set (55 patients). Monkman-NSCLC: 55 patients (one tissue microarray core each; 214 tiles), scored without retraining against reference texts generated with the same prompts. Required facts: the facts the responses are scored against, summed over responses, in each cohort. Five cell-cell families pooled: counts summed over the J-function, Ripley's K, TCM, NND and Spatiopath δa; All seven families pooled: counts summed over all families. ΔF1 = F1(DFCI-NSCLC) − F1(Monkman-NSCLC), given for SMILE and for zero-shot Lingshu-I-8B. Advantage difference = [F1(SMILE) − F1(zero-shot)] in DFCI-NSCLC minus the same quantity in Monkman-NSCLC; a value near zero means that the gain of SMILE over the unadapted model is preserved in the external cohort. 95% CI: percentile interval from independent bootstraps of patients within each cohort (2,000 resamples). P: two-sided unpaired permutation test of the cohort label at the patient level (10,000 permutations; the patients of both cohorts are pooled and reassigned at random to two groups of the original sizes, and the statistic is recomputed from the summed counts). Adjusted P: Benjamini-Hochberg adjustment across the 27 rows, separately for each of the three contrasts. Rows with an adjusted P below 0.05: for SMILE, PD-L1 TPS (Basic summary and Multi-turn) and all seven families pooled (Basic summary); for zero-shot, none; for the advantage difference, PD-L1 TPS (Basic summary and Multi-turn) and all seven families pooled (Basic summary and Complex Q&A).

File Name: tableS07_fact_f1_dfci_vs_monkman.csv

###### Supplementary Table 7b | Fact-level precision, recall and F1 of SMILE and zero-shot Lingshu-I-8B on Monkman-NSCLC, by metric family and conversation type.

External Monkman-NSCLC cohort (55 patients, one tissue microarray core each; tiles with an accepted reference text of the conversation type), scored without retraining. Columns, definitions of required facts, asserted statements, precision, recall and F1, confidence intervals and tests are those of Supplementary Table 6: counts are pooled over the scored responses; 95% CI, percentile interval of a bootstrap of patients (2,000 resamples); ΔF1 = F1(SMILE) − F1(zero-shot); P, two-sided paired permutation test at the patient level (10,000 permutations; smallest attainable P, 1 × 10⁻⁴); adjusted P, Benjamini-Hochberg adjustment across the 24 rows of the table.

File Name: tableS07b_fact_f1_monkman_smile_vs_zeroshot.csv

###### Supplementary Table 8 | Fact-level precision, recall and F1 for each of the 13 labels: SMILE, zero-shot Lingshu-I-8B and the GPT-5.6 Terra reference texts.

One row per label and conversation type. a) DFCI-NSCLC test set (55 patients; 1,254 Basic summary responses, 1,230 Complex Q&A responses and 4,656 Multi-turn answer turns). b) Monkman-NSCLC (55 patients; 212, 194 and 785). Each response was converted by GPT-5.6 Terra into class statements about the 13 labels and compared with the measured classes of the tile. Required: the facts the response is scored against for recall (those stated by the reference text for that tile and prompt, excluding labels that could not be evaluated for the tile); it is the same for the three models. Asserted: class statements the model made about the label. Correct: asserted statements that match the measured class. Recalled: required facts stated without contradiction. P (precision) = correct / asserted; R (recall) = recalled / required; F1 = harmonic mean of P and R, from counts pooled over responses; n/a, undefined because the denominator is zero. SMILE: the conversational model. Lingshu-I-8B: the same base model without adaptation, given the same prompts. GPT-5.6 Terra: the reference texts themselves passed through the same fact check, which gives the upper limit of the scoring procedure. The two joint rows arise when neither label of the J-function or Ripley's K family could be evaluated for a tile: the tile then carries one joint not-evaluable fact, and any class a model asserts for it counts as an incorrect statement (there are no required facts, so recall is undefined). These rows are included so that the counts add up to the family and overall totals of **Supplementary Tables 6 and 7**. No confidence interval or statistical test was computed for single labels.

File Name: tableS08_per_label_fact_scores.csv

###### Supplementary Table 9a | Per-class precision, recall and F1 of SMILE-MCQ on DFCI-NSCLC and Monkman-NSCLC.

SMILE-MCQ on the DFCI-NSCLC test question set and on the Monkman-NSCLC question set (Supplementary Table 3). Each question was asked three times with the answer options in rotated order, and the prediction for a question is the majority of the three answers; every answer of this model matched an answer option. Support: questions whose true class is the class of the row. Predicted: questions for which the model chose the class. Precision = correct / predicted; recall = correct / support; F1 = harmonic mean of the two. Classes are listed in the order of **Supplementary Table 2**, and the labels of a family (two, or three for Spatiopath δa) are pooled. No confidence interval or test is given per class; balanced accuracy with confidence intervals and tests against chance is given in **Supplementary Table 9b**.

File Name: tableS09a_mcq_class_metrics

###### Supplementary Table 9b | Balanced accuracy of SMILE-MCQ compared with chance on DFCI-NSCLC and Monkman-NSCLC.

Balanced accuracy: unweighted mean of the three per-class recalls of the majority answers (Supplementary Table 9a); chance is 1/3. Questions and Patients: size of the question set and number of patients who contribute (in Monkman-NSCLC a patient is one tissue microarray core). 95% CI: percentile interval of a bootstrap of patients (5,000 resamples with replacement, all questions of a patient kept together). P, patient bootstrap: one-sided; the fraction of bootstrap resamples with a balanced accuracy at or below 1/3 (smallest attainable value, 2 × 10⁻⁴). P, label permutation: one-sided; the true labels were permuted across questions 10,000 times with the predictions held fixed (smallest attainable value, 1 × 10⁻⁴). This test treats questions as independent and is given alongside the patient-level bootstrap. Holm-adjusted P: Holm adjustment across the seven families within a cohort, separately for each test. Per-class recall: classes in the order of Supplementary Table 2. The last column lists the classes whose recall is not above 1/3 in the one-sided patient bootstrap (unadjusted P of 0.05 or more), so that a family that exceeds chance on the strength of one class can be recognized.

File Name: tableS09b_mcq_balanced_accuracy_vs_chance.csv

###### Supplementary Table 9c | Difference in SMILE-MCQ balanced accuracy between DFCI-NSCLC and Monkman-NSCLC, by metric family.

Balanced accuracy of the majority answers of SMILE-MCQ (as in Supplementary Tables 9a and 9b) on the DFCI-NSCLC test question set and on the Monkman-NSCLC question set. Questions (patients): size of each question set and number of patients who contribute; a Monkman-NSCLC patient is one tissue microarray core. Difference = balanced accuracy (DFCI-NSCLC) − balanced accuracy (Monkman-NSCLC). 95% CI: percentile intervals from independent bootstraps of patients within each cohort (2,000 resamples). P: two-sided unpaired permutation test of the cohort label at the patient level (10,000 permutations): the patients of both cohorts were pooled and reassigned at random to two groups of the original sizes, all questions of a patient moving together, and both balanced accuracies were recomputed. Holm-adjusted P and BH-adjusted P: Holm and Benjamini-Hochberg adjustment across the seven families. Families with a Holm-adjusted P below 0.05: Ripley's K and PD-L1 TPS; with a BH-adjusted P below 0.05: Ripley's K, immune phenotype and PD-L1 TPS. The two question sets were built differently (the DFCI-NSCLC cell-cell questions were limited to 1,500 per family by sampling over labels and classes, whereas the Monkman-NSCLC set holds every tile with a defined label; Supplementary Table 3), and DFCI-NSCLC patients contribute more questions each, so the assumption of exchangeable patients in the permutation test is an approximation; the bootstrap interval of the difference does not depend on it.

File Name: tableS09c_mcq_cohort_contrast.csv

###### Supplementary Table 10 | Multiple-choice performance of all vision-language models for each of the 13 labels on DFCI-NSCLC.

DFCI-NSCLC test question set (Supplementary Table 3); one row per label, with the number of questions and patients. SMILE-MCQ (Lingshu-I-8B), MedGemma 1.5 4B MCQ and Gemma 4 E4B MCQ are the fine-tuned models of Table 1 (one adapter per base model trained on all seven families). The zero-shot columns are the same three base models without adaptation, given the same prompts. Lingshu-I-8B single-task (ablation) denotes three Lingshu-I-8B adapters trained with the same recipe, patients and questions on one group of tasks each (the five cell-cell families together; immune phenotype; PD-L1 TPS); it is shown to quantify the cost of training one model for all tasks and is not part of Table 1. Every question was asked three times with the answer options in rotated order. **a)** Balanced accuracy (unweighted mean of the three per-class recalls; chance 1/3) of the majority of the three answers. An answer that matches no answer option counts as a separate value, so a question whose majority answer is unmatched is scored as incorrect, as in Table 1. Unmatched answers occurred only for zero-shot MedGemma 1.5 4B (0 to 98.5% of answers, depending on the family). **b)** Accuracy of the answer option to which the model assigns the highest probability, which does not depend on matching the generated text to an option (chance depends on the class balance). **c)** One-vs-rest area under the receiver operating characteristic curve (AUROC) of the option probabilities (averaged over the three presentations and normalized to sum to one), averaged over the three classes (chance 0.5). 95% CI: percentile interval of a bootstrap of patients (2,000 resamples with replacement). A value of exactly 0.333 with a zero-width interval in a, or of 0.500 in **c**, indicates a model that gives the same answer or the same probabilities to every question of the label. Pooled within a family, the values of **a** reproduce the balanced accuracies of Table 1. No test between models is reported in this table.

File Name: tableS10_per_feature_mcq_results.csv

###### Supplementary Table 10b | Per-class one-vs-rest AUROC of SMILE-MCQ on DFCI-NSCLC.

SMILE-MCQ on the DFCI-NSCLC test question set, with the labels of a family pooled. AUROC of each class against the other two, from the option probabilities averaged over the three presentations of a question. Macro average: unweighted mean of the three class AUROCs. Questions in class: number of questions whose true class is the class of the row. 95% CI: percentile interval of a bootstrap of patients. The same quantity is plotted for both cohorts in **Extended Data Fig. 7a,b**.

File Name: tableS10b_smile_mcq_per_class_auroc.csv

###### Supplementary Table 10c | Performance of SMILE-MCQ for each of the 13 labels on Monkman-NSCLC.

SMILE-MCQ on the Monkman-NSCLC question set (every tile with a defined label among the 214 tiles; a patient is one tissue microarray core), applied without retraining. Balanced accuracy, accuracy of the most probable answer option, macro AUROC, the majority rule and the bootstrap of patients (2,000 resamples) are as in **Supplementary Table 10**. Class support: number of questions per true class, in the order of Supplementary Table 2. The question set is not class-balanced, so balanced accuracy and macro AUROC are the measures that can be compared with DFCI-NSCLC, whose values from **Supplementary Table 10** are repeated in the last two columns. The two cohorts are compared formally, by metric family, in **Supplementary Table 9c**.

File Name: tableS10c_smile_mcq_per_feature_monkman.csv

###### Supplementary Table 11 | Balanced accuracy of fine-tuned and zero-shot vision-language models on the external Monkman-NSCLC cohort.

The six models of Table 1 applied without retraining to the Monkman-NSCLC question set (214 tiles, 55 patients, one tissue microarray core per patient), with the prompts, answer matching and majority over three rotations of the answer options used for Table 1. Entries are balanced accuracy (mean per-class recall; chance 0.333) with 95% confidence intervals from 2,000 bootstrap resamples of patients. n: number of questions. Mean over families: unweighted mean of the seven balanced accuracies. Answers that match no answer option count as incorrect; they occurred only for zero-shot MedGemma 1.5 in the cell-cell families (29 to 99% of answers), which explains its values below 0.333. A value of 0.333 with a zero-width interval indicates a model that gives the same answer to every question of the family.

File Name: tableS11_table1_arms_monkman.csv

###### Supplementary Table 12 | Vision-only models, the abundance baseline and SMILE-MCQ on identical test questions, by metric family.

Balanced accuracy (mean per-class recall; chance 0.333) on the SMILE-MCQ test questions of the 55 DFCI-NSCLC test patients (8,748 questions), with 95% confidence intervals from 2,000 bootstrap resamples of patients (the same resamples for all models). Abundance baseline: a classifier given only the numbers and fractions of each cell type in the tile, with no spatial information. DINOv2 LoRA, H-Optimus-1 LoRA and CONCH LoRA: pretrained image encoders adapted with LoRA and given a classification head; for CONCH only the image encoder was used. For each question, the vision-only models and the abundance baseline predict the class with the highest probability for the tile and label of the question; SMILE-MCQ answers are the majority over three rotations of the answer options. Difference columns: model minus abundance baseline on the same questions, with the 95% confidence interval of a paired bootstrap of patients and, in parentheses, the two-sided bootstrap P value (not adjusted for multiple comparisons). Mean over families: unweighted mean of the seven balanced accuracies. All models were trained on the 382 training patients and selected on the 109 validation patients.

File Name: tableS12_vision_benchmark.csv

###### Supplementary Table 12b | Vision-only models, the abundance baseline and SMILE-MCQ on identical test questions, for each of the 13 labels.

As Supplementary Table 12, with one row per label instead of one per metric family: balanced accuracy on the SMILE-MCQ test questions of the 55 DFCI-NSCLC test patients with 95% confidence intervals from 2,000 bootstrap resamples of patients, and the difference of each model from the abundance baseline with a paired bootstrap interval and two-sided bootstrap P value (not adjusted for multiple comparisons). Mean over labels: unweighted mean of the 13 balanced accuracies, which differs from the mean over families of Supplementary Table 12 because families contain one to three labels.

File Name: tableS12b_vision_benchmark_per_label.csv

###### Supplementary Table 12c | Configuration and model selection of the vision-only models and the abundance baseline.

One row per model. Encoder and adaptation: the pretrained image encoder and how it was adapted (LoRA in all three vision-only models); these entries, and the pooling entry, do not apply to the abundance baseline, which has no image encoder. Pooling: the tile representation given to the classification head (class token together with the mean patch token). LoRA rank and alpha, learning rates of the encoder and of the classification head, batch size, maximum number of epochs and patience are the training settings. Epochs run: epochs completed before training stopped, which happened when the validation measure had not improved for the number of epochs given as patience. Best epoch: the epoch (counted from 0) with the highest mean one-vs-rest AUROC over the 13 labels on the validation patients; its weights were used for the test evaluation, and that AUROC is given in the next column. Training and validation tiles: tiles of the 382 training and 109 validation patients. All four models were evaluated on the 55 test patients.

File Name: tableS12c_vision_training.csv

###### Supplementary Table 12d | Difference in balanced accuracy between SMILE-MCQ and each vision-only model on identical test questions.

SMILE-MCQ minus vision-only model, in balanced accuracy, on the SMILE-MCQ test questions of the 55 DFCI-NSCLC test patients (8,748 questions). Entries are the difference with the 95% confidence interval of a paired bootstrap of patients (2,000 resamples) and, in parentheses, the two-sided bootstrap P value (not adjusted for multiple comparisons). Negative values mean that the vision-only model is more accurate. Mean over families: difference of the unweighted means of the seven balanced accuracies.

File Name: tableS12d_smile_mcq_vs_encoders.csv

###### Supplementary Table 13 | Sensitivity of multiple-choice performance to the class cutoffs: paired comparisons with the reference model.

Five multiple-choice models on Lingshu-I-8B were trained with the SMILE-MCQ recipe on the same patients and the same number of questions (27,743 each). They differ only in the cutoffs used to label the 11 cell-cell features, or in the random seed. R0: reference cutoffs S0. R0b: S0 with a different seed (a replicate that shows the variation from training alone). R1, R2 and R3: cutoff schemes S1 (every boundary 10 percentage points of prevalence lower), S2 (10 points higher) and S3 (tertiles) of Supplementary Table 2b, with the seed of R0. All models were scored on every tile of the 55 test patients with a defined label, without class balancing. Because a different cutoff changes the true class of some tiles, each comparison is restricted to matched tiles, that is, tiles whose class is the same under S0 and under the scheme of the compared model (all tiles for R0b). **a)** Balanced accuracy of the majority answer. **b)** Macro one-vs-rest AUROC. n tiles: matched tiles of the comparison (from 47 to 55 patients). R0 value: the measure for the reference model on those tiles. Difference = measure (model) − measure (R0) on the same tiles. 95% CI and P: paired bootstrap of patients (2,000 resamples with replacement, both models scored on each resample); the interval is the percentile interval of the differences and P is twice the smaller of the fractions of differences at or below zero and at or above zero (two-sided; resolution 5 × 10⁻⁴). P values are not adjusted for multiple comparisons; an asterisk marks P < 0.05. Unadjusted P was below 0.05 in 9 of 44 comparisons for balanced accuracy (R0b, 2; R1, 2; R2, 4; R3, 1) and in 10 of 44 for macro AUROC (R0b, 3; R1, 4; R2, 2; R3, 1); after Benjamini-Hochberg adjustment across the 44 comparisons of a measure, 6 and 6 remained. The largest absolute difference was 0.086 in balanced accuracy and 0.079 in AUROC.

File Name: tableS13_cutoff_sensitivity.csv

###### Supplementary Table 13b | Range of multiple-choice performance across cutoff schemes, seed-replicate difference and numbers of matched tiles.

One row per cell-cell label; models and schemes as in **Supplementary Table 13**. **a)** Balanced accuracy. **b)** Macro one-vs-rest AUROC. Test tiles: tiles of the 55 test patients with a defined label. Matched tiles: tiles whose class is the same under S0 and under the scheme. R0 to R3: the measure for each model on the tiles matched for its own scheme (R0 on all test tiles); the four values are therefore not computed on identical tiles and are compared pairwise in Supplementary Table 13. Range across schemes: the largest minus the smallest of the four values. Seed-replicate difference: absolute difference between R0 and R0b (same cutoffs, different seed) on all test tiles, the variation to be expected from training alone. Trend: whether the measure changes monotonically from S1 through S0 to S2. No statistical test is reported in this table.

File Name: tableS13b_sensitivity_ranges.csv

###### Supplementary Table 13c | Balanced accuracy of the five cutoff-sensitivity models on each task, including the tasks whose labels were not altered.

Balanced accuracy of the majority answer on the full test question set of each task (55 test patients; tiles not matched), with the difference from R0 in parentheses. Models as in **Supplementary Table 13**. The immune phenotype and PD-L1 TPS labels, training questions and test questions were identical in all five models, so their differences show how relabeling the cell-cell tasks affects the other tasks of the same model: immune phenotype changed by −0.013, −0.022 and −0.012 under S1 to S3, against −0.080 for the seed replicate, and PD-L1 TPS by −0.001, +0.003 and −0.040, against +0.018. For the cell-cell families the true classes differ between schemes, so the values of R1 to R3 cannot be compared directly with R0 (the matched-tile comparison is in Supplementary Table 13); they are listed for completeness. R0 was trained with the reference cutoffs on the fixed set of 27,743 questions of the sensitivity experiment; it is not the SMILE-MCQ model of **Table 1** (30,838 questions), whose values differ slightly. No confidence interval or test is reported in this table.

File Name: tableS13c_cross_task_invariance.csv

###### Supplementary Table 13d | Error rate of the reference multiple-choice model by distance of the tile from the nearest class cutoff.

Reference model R0 of the cutoff-sensitivity experiment (reference cutoffs S0; Supplementary Table 13), scored on every tile of the 55 test patients with a defined label. An error is a majority answer that differs from the true class. The distance of a tile from the nearest cutoff is measured in percentage points of prevalence: the absolute difference between the percentile of the tile's value and the percentile of the nearest cutoff in the test distribution of the feature. Borderline: within 10 points of a cutoff. Intermediate: between 10 and 20 points. Clear-cut: more than 20 points from any cutoff. For Spatiopath δa, tiles with δa = 0 (no significant accumulation, a class defined by a significance test and not by a cutoff) are tabulated separately and excluded from the other three groups. Gap: error rate of borderline tiles minus error rate of clear-cut tiles, with the 95% percentile interval of a bootstrap of patients (2,000 resamples); the interval excludes zero for 6 of the 11 labels. Over the 11 labels pooled, the error rate is 0.506 for 3,569 borderline tiles and 0.350 for 2,875 clear-cut tiles.

File Name: tableS13d_boundary_proximity.csv

###### Supplementary Table 14 | Shuffled-image control for SMILE-MCQ on the DFCI-NSCLC test questions.

Balanced accuracy (mean per-class recall; chance 0.333) of SMILE-MCQ with 95% confidence intervals from 2,000 bootstrap resamples of patients. Original image: the test questions as in Table 1. Shuffled image: every test question keeps its text, answer options and label but is shown the tile of a different patient, drawn from the questions on the same label. Scored against the question's label: the answers are compared with the label of the tile the question was written for; a value at chance shows that the answers do not come from the question text. Scored against the shown tile's label: the same answers are compared with the label of the tile that was actually shown. Last column: fraction of questions for which the answer given to the substituted tile equals the answer the model gave, in the original run, to the question belonging to that tile. Mean over families: unweighted mean of the seven balanced accuracies.

File Name: tableS14_shuffled_image_control.csv

###### Supplementary Table 15 | Required facts in the SMILE training text compared with the prevalence of each class, by label and conversation type.

Training texts of the 382 training patients (8,774 Basic summaries, 8,580 Complex Q&A, 8,405 Multi-turn conversations; one text per tile and type). A required fact is a fact of the tile's record that the text had to state with the correct class (Methods). Basic summary: immune phenotype, PD-L1 TPS and the two evaluated cell-cell facts with the least frequent classes in the cohort, fixed before generation. Complex Q&A: the facts the generator cited in support of its answer. Multi-turn: the facts cited in any turn, counted once per conversation. Tiles: tiles with the class, n (% of tiles on which the label was evaluated). Required: texts that required the label with that class, n (% of all texts that required the label with a class). Ratio: % among required facts divided by % among tiles; above 1, the class is over-represented in the required facts. Not evaluated (Ripley's K and J-function only): tiles on which the measurement could not be made (% of all tiles), and texts that cited the fact, which was allowed only when the text says the measurement is unavailable; never required in a Basic summary. All classes: tiles on which the label was evaluated, and texts that required the label with a class (% of all texts). In Basic summaries the selection over-represents the least prevalent cell-cell classes (ratios up to 5.6), and the most prevalent class of each cell-cell label makes up at most 6.1% of its required facts. In Complex Q&A (ratios 0.60–1.76) and Multi-turn conversations (0.85–1.17), required classes follow tile prevalence closely. The CSV also gives the counts over all accepted texts of the three splits, and per-turn counts for Multi-turn. No statistical test is reported in this table.

File Name: tableS15_required_facts.csv

###### Supplementary Table 15b | Size and composition of the required sets of the SMILE training text by conversation type.

Training texts as in Supplementary Table 15. Required facts with a class per text: labels the text had to state with the correct class (Multi-turn: union over turns); per turn: the same count per question-answer exchange. Cell-cell share: fraction of required facts that belong to the 11 cell-cell labels; the rest are immune phenotype and PD-L1 TPS. Texts requiring a least-prevalent class: texts with at least one required fact whose class is the least prevalent class of its label among the training tiles. Texts with a required decline: texts that cite a not-evaluated Ripley's K or J-function fact and state that it cannot be determined. No statistical test is reported in this table.

File Name: tableS15b_required_set_size.csv

###### Supplementary Table 16 | Reference-free scoring of free-text responses: correctness of the facts SMILE and zero-shot Lingshu-I-8B state, by cohort, metric family and conversation type.

Same test responses and verifier extractions as Supplementary Tables 6 and 7b, scored without reference to the facts the reference text was required to state. Only facts a model states are scored, against the tile's fact record; omitted facts do not enter either measure. A stated fact is a class stated for a label, or a statement that a label could not be assessed although the tile has a class; a correct statement that a not-evaluated label could not be assessed is not scored. Accuracy: correct stated facts / stated facts. Stated-fact F1: for each label and class, F1 = 2TP / (2TP + FP + FN), averaged without weights over the label-class combinations with at least one stated fact, so that a model always stating the most common class scores low. Values that rest on few stated facts are unstable; this applies to zero-shot Basic summaries, and to the reference texts, which score below 1 on some Basic-summary rows despite an accuracy of 0.958 or more. Required-set ΔF1: the difference in fact-level F1 of Supplementary Tables 6 and 7b, recomputed from the same files. 95% confidence intervals from 2,000 bootstrap resamples of patients (paired for differences); P from a two-sided paired permutation test exchanging the two models' per-patient counts (10,000 permutations), adjusted with the Benjamini-Hochberg procedure across the 24 rows of a cohort.

File Name: tableS16_stated_fact_scores.csv

###### Supplementary Table 16b | Correctness of SMILE and zero-shot Lingshu-I-8B on the facts both models stated in the same response.

As Supplementary Table 16, restricted prompt by prompt to the labels for which both models made a scored statement, so the two models are compared on identical facts and the comparison does not depend on which facts each model chose to state. Facts stated by both: number of such facts, and their share of all facts each model stated. Accuracy and stated-fact F1 as in Supplementary Table 16; confidence intervals, permutation tests and adjustment as in Supplementary Table 16.

File Name: tableS16b_matched_fact_scores.csv

###### Supplementary Table 16c | How much SMILE, zero-shot Lingshu-I-8B and the reference texts say about the 13 spatial metrics, and why required facts are missed.

Responses and statements as in Supplementary Table 16. No statement: responses that make no scored statement about any of the 13 labels. Correct statements per response: correct scored statements divided by the number of responses; it does not depend on the reference text and rewards both saying more and being right. Evaluated labels addressed: share of the labels with a class in the tile's record about which the response makes a statement. Required facts addressed and stated correctly: share of the facts the reference text for the same prompt was required to state about which the response makes any statement, and that it states with the correct class (the recall of Supplementary Tables 6 and 7b; recall is the product of the share addressed and the accuracy on the addressed facts). Missed required facts omitted: among required facts not stated correctly, the share about which the response says nothing; the rest were misstated. 95% confidence intervals from 2,000 bootstrap resamples of patients. No statistical test is reported in this table.

File Name: tableS16c_informativeness.csv

###### Supplementary Note 1 | Description of system prompts and question templates for text generation

File Name: supplementary_note1_prompts.md
